# The mycobacterial virulence factor Erp makes distinct contributions to cell envelope protection and virulence

**DOI:** 10.64898/2026.12.09.772481

**Authors:** Jonathan K Shanahan, Kenny Jungfer, Jan Böhning, Albel Singh, Sudagar S Gurcha, Gurdyal S Besra, Tanmay AM Bharat, Lalita Ramakrishnan

## Abstract

The mechanism of action of Erp (<u>e</u>xported repetitive <u>p</u>rotein), the first identified *Mycobacterium tuberculosis* virulence factor, remains elusive. Three models are proposed for how Erp mediates virulence: by interacting with host determinants after export, by interacting with an adenylyl cyclase in the cytoplasm, or by strengthening the mycobacterial envelope permeability barrier. Here, we combine biochemical and genetic approaches with the *Mycobacterium marinum-*zebrafish tuberculosis model to show that Erp localizes predominantly to the cell wall/outer membrane (mycomembrane) and is enriched at the septum during division. We find that cell envelope localization is required for Erp to promote growth specifically in macrophages and show that this activity accounts for its contribution to virulence. Erp is present in pathogenic and environmental mycobacteria; its conserved terminal regions flank a central repeat region that varies between species. Deletion analysis reveals that Erp mediates both barrier function and virulence, but these functions are separable: the terminal regions are required for septal localization and barrier function, whereas the repeat region is dispensable for both. However, all three regions contribute similarly to virulence. Alanine substitutions in both terminal regions impair virulence without altering antibiotic susceptibility, revealing an additional role for the termini in this process. Furthermore, heterologous repeat regions do not fully restore virulence when swapped between species. Thus, Erp’s conserved termini make separable contributions to barrier function and virulence, with the variable repeat region enabling the latter in a species-dependent manner, potentially by organizing the termini into a functional configuration.

## INTRODUCTION

When Erp (<u>e</u>xported repetitive <u>p</u>rotein) was identified as a *Mycobacterium tuberculosis* (Mtb) secreted protein in a genetic screen (1, 2), it was found to have sequence similarity to a previously described *Mycobacterium leprae* antigen that provoked antibody responses, as seen with leprosy patient sera (3). Therefore, Erp evoked great interest among tuberculosis (TB) researchers because of its potential antigenicity, which was confirmed when sera from *Mycobacterium bovis* infected cattle bound both *M. bovis* and Mtb Erp, indicating a robust antibody response (4). Following this, a seminal study showed that Erp played a role in Mtb virulence: a targeted *erp* deletion mutant displayed a significant growth defect in mice but grew normally in axenic culture (5). The Mtb *erp* mutant was also attenuated for growth in cultured macrophages (5). Although immunoelectron microscopy found Erp associated with the surface of axenically-grown mycobacteria, during infection of cultured macrophages some Erp was also found in the phagosomal lumen and even in vesicles that were outside the phagosome. This led to the idea that intracellularly trafficked Erp interacts with host determinants to promote intramacrophage growth and virulence (5).

Erp is exclusively found in mycobacteria and has no significant sequence homology to other proteins outside the genus. Together with the lack of published experimental structures, this has precluded prediction of molecular function (1, 3, 6). Erp was initially thought to be present exclusively in pathogenic mycobacteria and absent in saprophytic ones (1). Since it is also a highly antigenic secreted protein, it was suggested to be a “classical” virulence factor (7, 8). However, it was subsequently identified in multiple mycobacteria, including the saprophyte *Mycobacterium smegmatis* (6). Whole genome sequencing has since confirmed that Erp is present in all mycobacteria sequenced to date, including 45 diverse species (9) (Appendix S1).

Multiple studies demonstrate clearly that Erp contributes to the mycobacterial permeability barrier in pathogens and saprophytes alike (10–12). *erp* mutants in Mtb and its close genetic and pathogenetic relative *Mycobacterium marinum* (Mm) are hypersusceptible to multiple classes of antibiotics (10, 12, 13), suggesting that loss of Erp leads to cell envelope defects. *erp* mutants in the poorly pathogenic saprophyte *M. smegmatis* have increased sensitivity to the anionic detergent sodium dodecyl sulfate (SDS) (11). Taken together, these findings have led to a model where cell-surface associated Erp maintains envelope integrity in mycobacteria. Whether Erp’s effects on virulence stem from this barrier function is unclear. In pathogens, the secreted form of Erp has been proposed to have taken on an additional unspecified role in virulence (5, 11, 14). Lastly, based on interactions found in a yeast two-hybrid screen, cytoplasmic Erp was proposed to mediate virulence through interactions with a cytoplasmic Mtb protein to affect mycobacterial cytoplasmic or luminal processes (15).

Mm, used as a surrogate for Mtb pathogenesis studies, has been instrumental in understanding roles of important Mtb virulence factors (16–22). We have found that *erp* mutant Mm, like its Mtb counterpart, is attenuated for virulence in leopard frogs and zebrafish and compromised for growth in zebrafish and murine macrophages (5, 10). Here, we show that in Mm both Mtb and Mm Erp are functionally equivalent. Erp is predominantly located in the mycobacterial cell wall/mycomembrane, localizing to the division septum and newly formed poles. We link this localization to its role in macrophage growth, a critical mycobacterial virulence trait (23, 24). By identifying distinct contributions of the conserved terminal regions and variable repeat region to localization, antibiotic resistance and macrophage growth, we show that Erp’s roles in barrier function and virulence are separable.

## RESULTS

### Mm and Mtb Erp are functionally equivalent

The findings that both Mm and Mtb Erp promote antibiotic resistance, macrophage growth and virulence suggest that the two proteins are functionally equivalent (5, 10, 18). To confirm this, we used either Mm or Mtb Erp to complement two null mutants (which we refer to as *erp* mutants) – the previously published Mm *erp* deletion mutant (Δ*erp*) (10) and an *erp* transposon mutant (*erp*::Tn) isolated from a Mm transposon library (21). These two mutants are similarly hypersusceptible to antibiotics and compromised for growth in cultured macrophages and zebrafish larvae (Fig. S1 A– C). Importantly, both Mm and Mtb Erp complemented comparably in these assays (Fig. S1 D–F). These findings confirm that Mtb and Mm Erp are functionally equivalent. For further complementation analyses we focused on Mtb Erp derivatives.

### Erp promotes virulence by enabling mycobacterial growth in macrophages in a bacterium-intrinsic manner

The fact that Erp confers resistance to multiple antibiotics with diverse targets (10, 13) suggests that this resistance is mediated by cell envelope–associated Erp (5, 11, 15). Envelope-associated Erp could likewise promote mycobacterial growth in macrophages (10). However, Erp has also been reported to be in the cytoplasm and secreted out of the bacteria (5, 11, 15) and prior studies have attributed Erp’s virulence effects to these forms (14, 15). We therefore tested specific predictions of these alternative models.

If secreted Erp contributes to virulence, then co-infection with wild-type bacteria might rescue the attenuation of the *erp* mutant. However, when we co-infected zebrafish larvae with similar numbers of green-fluorescent wild-type and red-fluorescent *erp* mutant Mm, the attenuated growth of the *erp* mutant was not rescued (Fig. 1A), even within an individual macrophage infected with both strains (Fig. 1B). Accordingly, wild-type bacteria predominated in the forming granulomas (Fig. 1C). To test the role of cytoplasmic Erp, we complemented *erp* mutant Mm with Erp lacking its predicted signal sequence (amino acids 2–22 (1)) (ErpΔS), which should prevent Erp from being exported from the cytoplasm (see Fig. 2C). Without exported Erp, we expected this strain, like the mutant (10), to be susceptible to rifampicin and erythromycin, as indeed was the case (Fig. 1D). Importantly, the ErpΔS strain was also compromised for virulence, showing that cytoplasmic Erp is not sufficient to confer virulence (Fig. 1E). Arguing further against a cytoplasmic role, a transposon mutant in the previously proposed cytoplasmic binding partner Rv2212 (MMAR_3257) (15) displayed normal virulence (Fig. 1F).

**Fig. 1.**
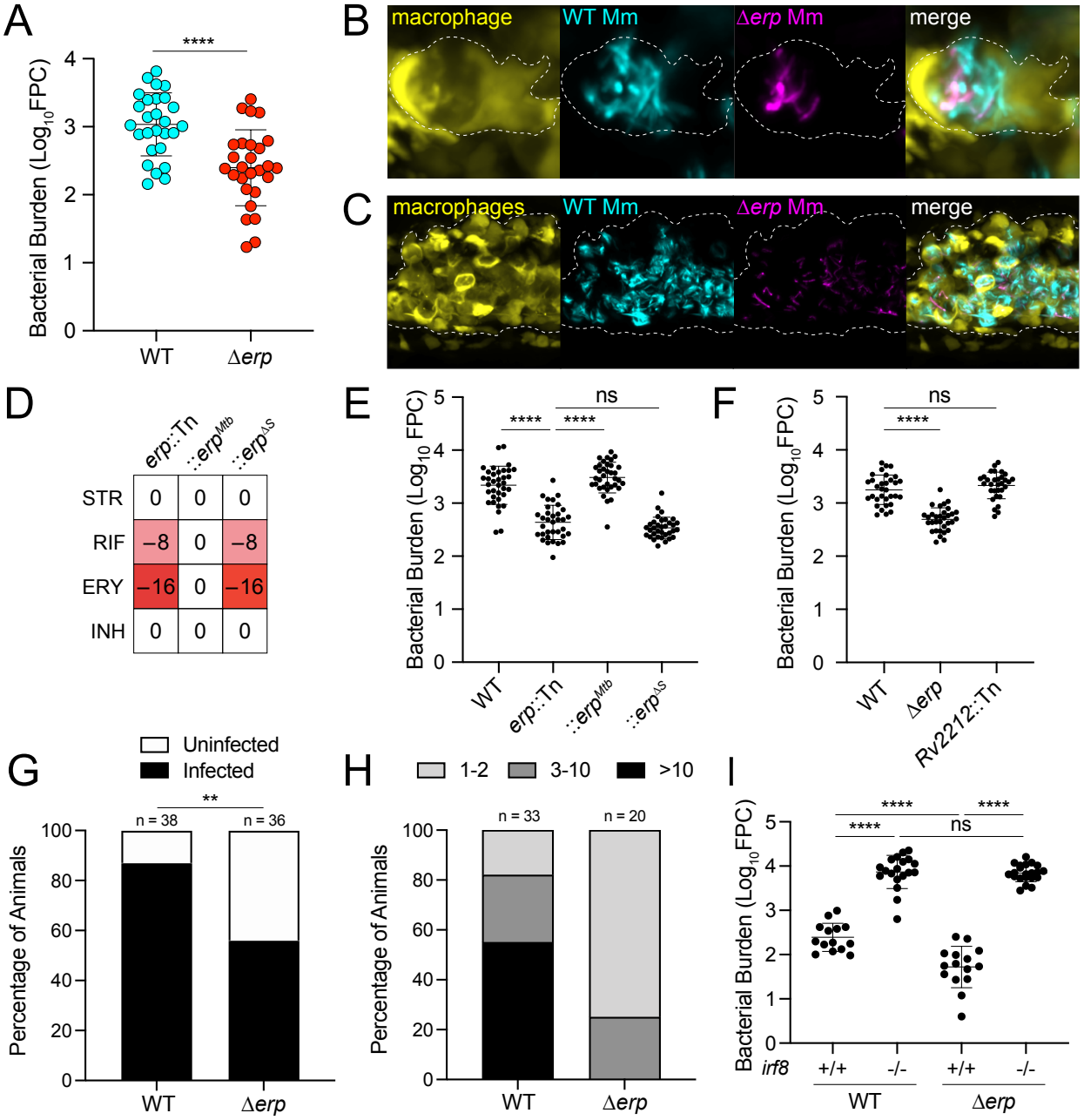
Cell envelope Erp mediates virulence by resisting macrophage killing. (A) 4 days post infection (dpi) bacterial burdens in WT larvae coinfected in the caudal vein with mWasabi-expressing WT Mm and tdTomato-expressing Δ*erp* Mm. (B) 5 dpi denoised images of attenuated Δ*erp* Mm (magenta) colocalising with non-attenuated WT Mm (cyan) in an individual YFP labelled macrophage and (C) in an early granuloma. (D) Fold change in MICs for Mm strains relative to WT, determined after 10-day incubation at 33°C on 7H10 agar. STR, streptomycin; RIF, rifampicin; ERY, erythromycin; INH, isoniazid. (E) 5 dpi bacterial burdens in larvae infected in the caudal vein with WT, *erp*::Tn, ::*erp^Mtb^*, and ::*erp*^Δ*S*^ Mm. (F) 5 dpi bacterial burdens in larvae infected in the caudal vein with WT, Δ*erp* and *Rv2212*::Tn Mm. (G) Percentage of larvae still infected at 5 dpi following infection in the CV with a single WT or Δ*erp* Mm. (H) Bacterial numbers in infected larvae from (G). (I) 4 dpi bacterial burdens in larvae from an *irf8^st95/+^* incross infected in the caudal vein with WT or Δ*erp* Mm. (A, E, F, and I) Approximate colony forming units (CFU) injected listed in Table S5. Symbols represent values from individual animals; horizontal lines, mean values; error bars, SD. (G and H) n indicates animals per group. Representative of 2 (A), 3 (E–H), and 5 (I) independent experiments. Statistical analyses; two-tailed paired t test (A), one-way ANOVA with Tukey’s post-test (E, F, and I), or Fisher’s exact test (G). ns: not significant; \*\**p*<0.01, ****p<0.0001.

**Fig. 2.**
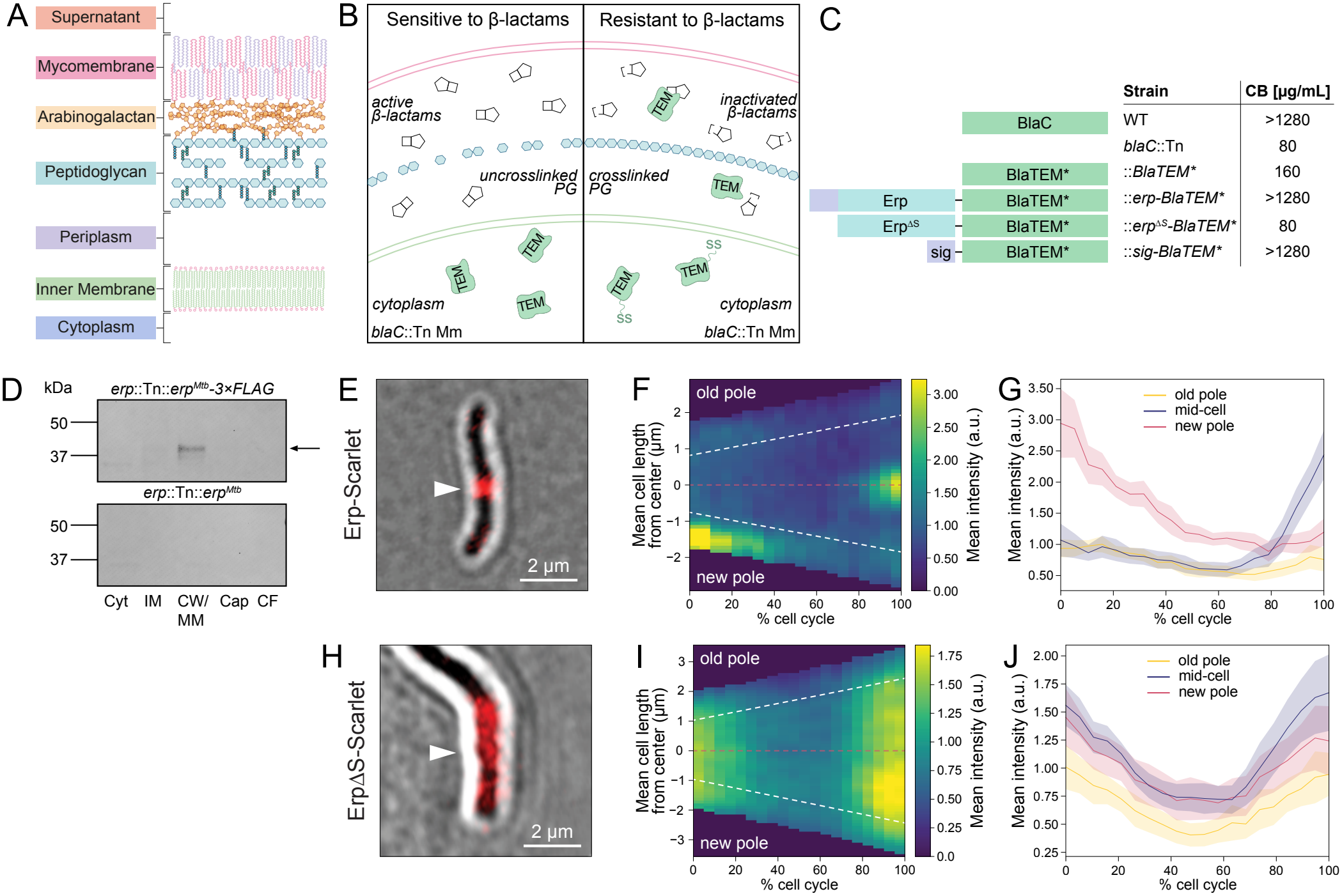
Erp is predominantly localized in the mycobacterial cell wall/outer membrane complex and localizes to the septum. (A) Cartoon of cell envelope based on features observed in cryo-EM sections of Mtb. (B) Schematic of β-lactamase reporter for bacterial protein export. Fusing a signal sequence or secreted protein to BlaTEM permits its export and restores β-lactam resistance to *blaC*::Tn Mm. (C) Complementation construct schematic and carbenicillin minimum inhibitory concentrations (MIC) for annotated Mm strains after 10-day incubation at 33°C on 7H10 agar. (D) Anti-FLAG immunoblot of cytoplasm (Cyt), inner membrane (IM), cell wall/mycomembrane (CW/MM), capsule (Cap) and culture filtrates (CF) fractions of *erp*::Tn::*erp^Mtb^-3*×*FLAG* and *erp*::Tn::*erp^Mtb^* Mm. Arrow indicating Erp-3×FLAG. (E–J) Time-lapse confocal imaging of Mm expressing (E–G) full length Erp-Scarlet or (H–J) ErpΔS-Scarlet. (E and H) Representative composite images showing the fluorophore localization at the cell-cycle timepoint of maximal fluorescence intensity. (F and I) Demographs of Scarlet mean fluorescence intensity along the long axis (top: old pole; bottom: new pole) as a function of normalized cell-cycle progression (0–100%). (G and J) Mean fluorescence intensity at the inherited old pole (yellow), the new pole formed at division (red) and at the mid-cell/septum (blue) over normalized cell-cycle time. Shaded areas = 95% confidence interval. Average of two independent experiments, n = 20 bacteria.

These results favor a model in which envelope-localized Erp promotes growth in macrophages as well as resistance to antibiotics. To probe this further, we tested whether Erp mediates resistance to macrophage killing. We infected animals with a single wild-type or *erp* mutant bacterium and assessed infection after 5 days. Only 13% of animals had cleared wild-type infection as expected (16); in contrast, over three times as many (44%) had cleared *erp* mutant bacteria (Fig. 1G). Thus, the *erp* mutant was more susceptible to killing by macrophages. To determine whether host defenses also prevented *erp* mutant bacteria from growing, we examined the animals that had not cleared infection to see if the bacteria had multiplied. We were able to distinguish animals with 1–2 bacteria (no growth) from those with 3–10 bacteria (moderate growth) and >10 bacteria (abundant growth) (Fig. 1H). 18% of animals infected with wild-type Mm showed no bacterial growth, whereas 55% showed abundant growth. In contrast, 75% of the larvae infected with *erp* mutant Mm showed no growth, and none showed abundant growth (Fig. 1H). These data indicate that Erp also enables ongoing mycobacterial growth in macrophages.

Next, we asked whether Erp’s role in virulence stems solely from promoting growth in macrophages. If so, then *erp* mutant bacteria should not be attenuated in animals lacking macrophages. To test this, we infected larval siblings derived from a heterozygous *irf8* incross, as homozygous *irf8* mutant zebrafish have a near-complete lack of macrophages during early development (25). In line with our expectation, macrophage-depleted (*irf8^−/−^*) larvae had higher wild-type bacterial burdens than their macrophage-replete (*irf8^+/+^*) siblings, due to unfettered extracellular growth (Fig. 1I) (18, 26). Also as expected, *erp* mutant bacterial burdens were lower than wild-type bacterial burdens in macrophage-replete larvae (Fig. 1I). Importantly, *erp* mutant and wild-type bacterial burdens were comparable in macrophage-depleted larvae (Fig. 1I), suggesting that the requirement for Erp in virulence is accounted for by its ability to promote intramacrophage growth. In sum, these findings suggest that envelope-localized Erp acts in a bacterium intrinsic manner to promote virulence specifically by enabling mycobacteria to resist macrophage killing.

### Erp is predominantly localized to the mycobacterial cell wall/mycomembrane and is enriched at the division septum and new poles

Erp has been reported by different laboratories to be present in every compartment of the mycobacterial cell – the cytoplasm, inner membrane, cell wall/mycomembrane, and capsule – as well as in the supernatant (Fig. 2A) (5, 11, 15). Given our findings that envelope-associated Erp promotes virulence, we sought to determine Erp’s predominant localization in the cell. First, we used a β-lactamase reporter assay to determine whether Erp is transported across the inner membrane (Fig. 2B) (27). This approach exploits the fact that mycobacteria encode the β-lactamase BlaC, which is secreted into the periplasm where it hydrolyzes β-lactam antibiotics (28). Accordingly, *blaC* mutants are hypersusceptible to carbenicillin, and we confirmed this for a Mm *blaC* mutant (Fig. 2C). We complemented *blaC* mutant Mm with the *Escherichia coli* β-lactamase BlaTEM-1 lacking its signal sequence (BlaTEM-1*). As expected, this construct failed to restore resistance to carbenicillin, consistent with its retention in the cytoplasm (Fig. 2 B and C). In contrast, fusing Erp to the N terminus of BlaTEM-1* restored resistance, showing that Erp facilitates periplasmic translocation of BlaTEM-1* (Fig. 2 B and C). Fusion of ErpΔS failed to restore resistance, whereas fusing only the Erp signal sequence (sig) did (Fig. 2C). Together, these experiments show that Erp is transported across the inner membrane and that the first 22 amino acids are sufficient for this export.

To examine Erp’s localization in the cell envelope, we next complemented the *erp* mutant with C-terminal 3×FLAG-tagged Erp, which restores antibiotic resistance and virulence to the *erp* mutant (Fig. S2 A and B). We collected the supernatant (culture filtrate) and then fractionated lysed bacteria into cytoplasm, inner membrane, cell wall/mycomembrane complex and capsule. Probing 10 µg of protein from these fractions with anti-FLAG antibody, we found that Erp-3×FLAG was predominantly in the cell wall/mycomembrane complex (Fig. 2 A and D). We could not detect Erp in the culture filtrate or cytoplasm and found only trace amounts in the inner membrane and capsule fractions, even after loading 50 µg of protein (Fig. S2C).

It was recently reported that *M. smegmatis erp* is transcriptionally regulated during the cell cycle, with expression increasing prior to division (29). Therefore, we examined Erp protein expression and localization in relation to cell division. We fused mScarlet2-I to the C-terminus of full-length Erp and used it to complement *erp* mutant Mm to generate an Erp-Scarlet strain. Time-lapse confocal fluorescence microscopy of Erp-Scarlet confirmed that Erp was also upregulated prior to division (Fig. 2 E–G; Movie S1). Moreover, we found that late in the cell cycle, Erp became enriched at the septum. Following septation, Erp remained associated with the newly formed pole of each daughter cell before declining to a basal level that was maintained until the next division cycle (Fig. 2 F and G; Movie S1). We next fused mScarlet2-I to the C-terminus of ErpΔS to generate ErpΔS-Scarlet. ErpΔS-Scarlet was cell cycle–regulated but had no septal or polar localization, with diffuse fluorescence signal throughout the cell. This indicates that export into the cell wall/mycomembrane is not required for cell cycle regulation but is required for septal and polar localization (Fig. 2 H–J; Movie S2). These findings show that Erp is upregulated just prior to cell division and is localized to the septum and new poles.

### Erp influences the mycobacterial surface and permeability barrier without altering bulk lipid composition and cell envelope ultrastructure

Erp-deficient *M. smegmatis* and *M. bovis* BCG have altered colony morphology on agar plates, consistent with having an envelope defect (5, 6, 30–33). We found that Erp-deficient Mm also formed smaller, rounder and smoother colonies than wild-type bacteria (Fig. 3A). This phenotype, indicative of envelope perturbations, resembles that of mycobacteria with defects in lipid composition, particularly mycolic acids in the mycomembrane (30–34). Moreover, the antibiotic hypersusceptibilities of the *erp* mutant are similar to those of mutants in KasB, an enzyme involved in mycolate elongation (10, 30, 35). However, in contrast to the *kasB* mutant, *erp* mutant bacteria exhibited strong “acid fast” staining, which reflects retention of carbol fuchsin after acid-alcohol decolorization, a property attributed to the integrity of the mycobacterial mycolic acid mycomembrane (30, 36–39) (Figs. 3B and S3A). Furthermore, thin layer chromatography revealed no substantive differences in the composition of the mycolic acid methyl esters and total extractable lipids between wild-type and *erp* mutant bacteria (Fig. S3 B–J). We next performed electron cryotomography (cryo-ET) to examine the cell envelope ultrastructure of the *erp* mutant. Mutant and wild-type cell envelopes were indistinguishable by cryo-ET (Fig. 3C) and had the same appearance as our previous reports (40, 41). Thus, loss of Erp alters mycobacterial morphology and antibiotic susceptibility without detectable gross changes in cell envelope lipid composition or ultrastructure.

**Fig. 3.**
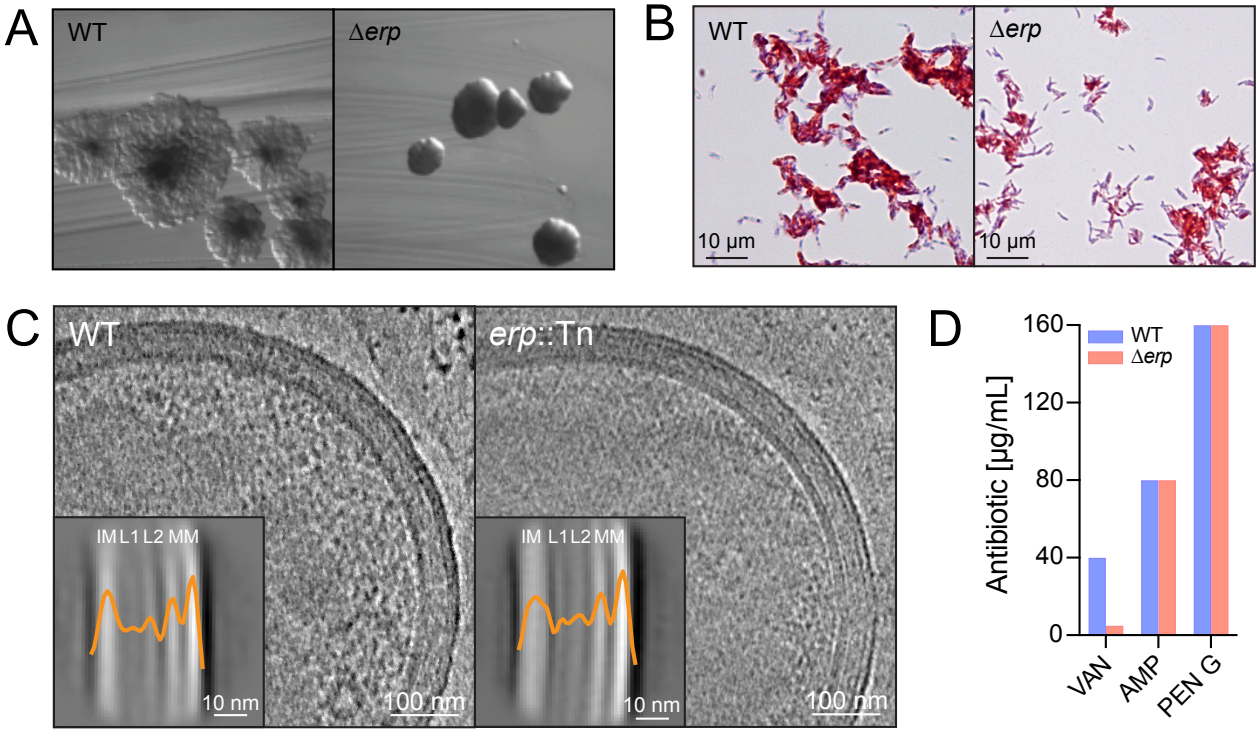
Erp influences mycobacterial morphologies without altering cell envelope lipid composition and ultrastructure. (A) Colony morphologies of WT and Δ*erp* Mm grown on 7H10 agar plates. (B) WT and Δ*erp* Mm stained acid-fast with Kinyoun stain. (C) Tomograms of WT and *erp*::Tn Mm with average densities over the whole bacterial cell and line profiles of the averaged densities (insert). Inner membrane (IM), layer 1 (L1), layer 2 (L2) and mycomembrane (MM) annotated. (D) MICs for WT and Δ*erp* Mm after 10-day incubation at 33°C on 7H10 agar. VAN, vancomycin; AMP, ampicillin; PEN G, Penicillin G.

Localization of Erp to the cell wall/mycomembrane (Fig. 2 C–E) would predict that mutants have increased permeability specifically in the mycomembrane. Previous findings showed that *erp* mutant Mm is hypersusceptible to rifampicin, erythromycin and chloramphenicol, which inhibit cytoplasmic functions, suggesting increased antibiotic penetration (10, 42, 43). This, however, does not distinguish between defects in the inner membrane or mycomembrane. The mutant was also hypersusceptible to polymyxin B, which permeates both (10, 44, 45). We took advantage of the fact that vancomycin, a large glycopeptide antibiotic that inhibits peptidoglycan synthesis (46), is broadly ineffective against almost all Gram-negative bacteria as it is prevented from reaching the peptidoglycan layer by the outer membrane (47). In *E. coli*, mutations that increase outer membrane permeability sensitize them to vancomycin (48–50). Mtb mutants that lack the mycomembrane lipid phthiocerol dimycocerosate (PDIM) are also hypersusceptible to vancomycin (51). Similarly, we found that *erp* mutant Mm was hypersusceptible to vancomycin (Fig. 3D). The *erp* mutant had normal susceptibility to other β-lactam drugs that also target peptidoglycan synthesis and are normally able to cross the intact mycomembrane (Fig. 3D). This control shows that vancomycin hypersusceptibility is due to increased vancomycin penetration rather than a general increase in sensitivity to inhibition of peptidoglycan synthesis. In all, these findings show that Erp’s localization to the cell wall/mycomembrane specifically increases the barrier function of this layer.

### Erp’s conserved N and C termini are required for septal localization and barrier function

Erp consists of evolutionarily conserved N- and C-terminal regions flanking a central variable region of tandem repeats with the consensus sequence of proline, glycine, leucine, threonine and serine (PGLTS) (1, 6). Extending this analysis (6), we confirmed that the N-terminus (Erp-N; residues 1–80 in Mtb) containing the signal sequence (residues 2–22 in Mtb) is conserved (Fig. 4 A and B). We also confirmed that the C-terminal region (Erp-C; residues 176–284 in Mtb) comprises a proximal conserved segment (residues 176–251 in Mtb) and a distal variable segment rich in proline and alanine (residues 252–284 in Mtb) (52) (Figs. 4 A and B). Finally, we confirmed that the central repeat region (Erp-R; residues 81–175 in Mtb) varies between species in both length and sequence (6) (Fig. 4 A and B). AlphaFold3 predicts Erp-R to be unstructured, whereas Erp-N and Erp-C are predicted to contain an α-helix within their conserved segments (Figs. 4C and S4 A and B) (53, 54). AIUPred also predicts a high probability of disorder in the regions linking α-helical segments, particularly in Erp-R (Fig. S4C) (55, 56). This is consistent with circular dichroism analyses indicating a high random coil content in solution (15). Erp therefore appears to adopt an architecture in which conserved, partly structured termini flank an intrinsically disordered repeat region.

**Fig. 4.**
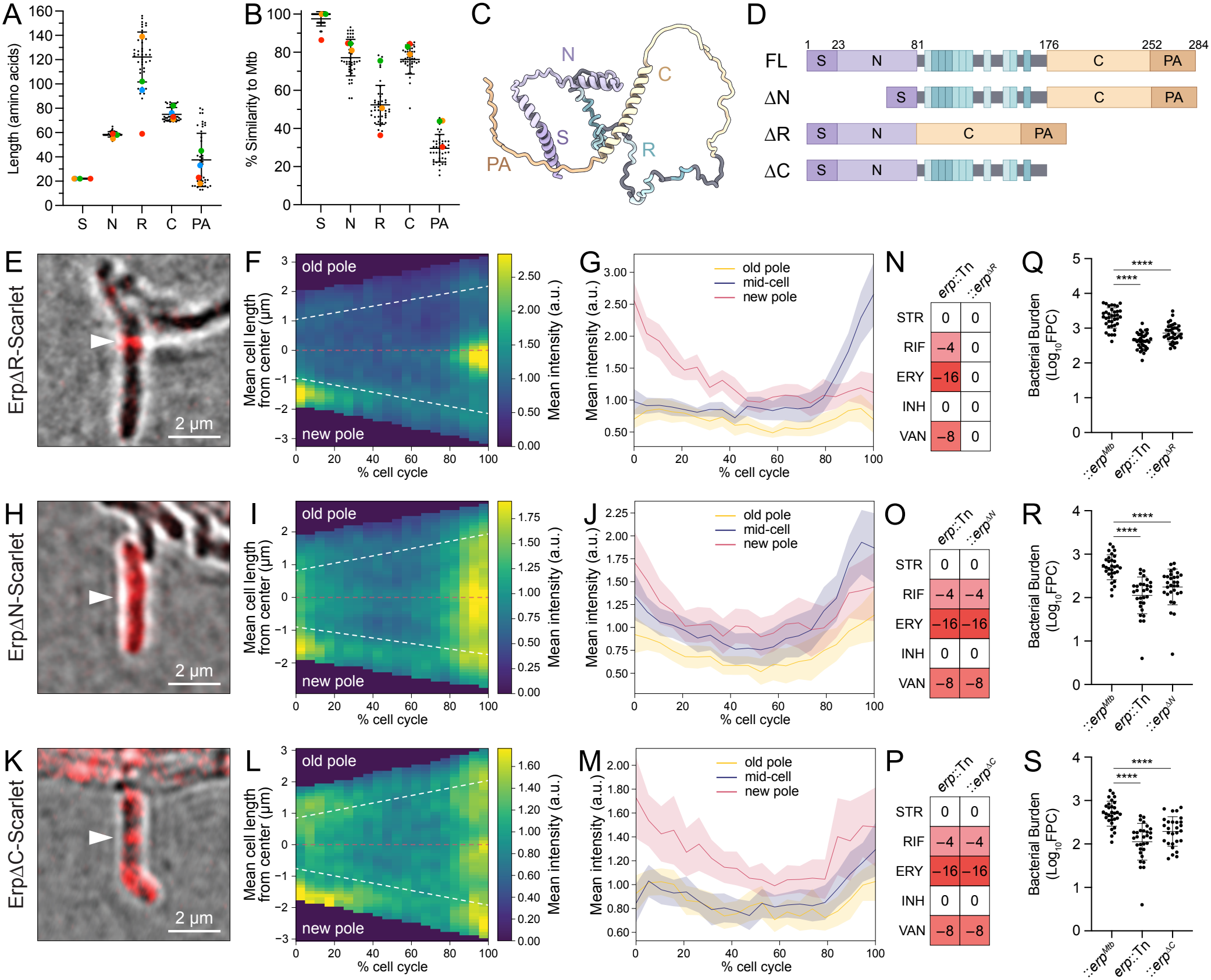
Erp’s variable, flexible, central repeat region is not required for localization or barrier function but is required for virulence. (A) Amino acid length of Erp domains, blue = Mtb, green = Mm, orange = *M. smegmatis* and red = *M. leprae*. (B) Percent similarity to Mtb Erp of each region. (C) AlphaFold3 structure prediction of Mtb Erp. (D) Schematic of Erp domain truncation constructs. PGLTS repeats marked in blue. Dark blue = PGLTS, mid-tone blue = one amino acid change, pale blue = two amino acid changes. (E–M) Time-lapse confocal imaging of Mm expressing (E–G) ErpΔR-Scarlet, (H–J) ErpΔN-Scarlet, or (K–M) ErpΔC-Scarlet. (E, H, K) Representative composite images showing the fluorophore localization at the cell-cycle timepoint of maximal fluorescence intensity. (F, I, L) Demographs of Scarlet mean fluorescence intensity along the long axis (top: old pole; bottom: new pole) as a function of normalized cell-cycle progression (0–100%). (G, J, M) Mean fluorescence intensity at the inherited old pole (yellow), the new pole formed at division (red) and at the mid-cell/septum (blue) over normalized cell-cycle time. Shaded areas = 95% confidence interval. Average of two independent experiments, n = 20 bacteria. (N–P) Fold change in MICs for Mm strains relative to ::*erp^Mtb^*, determined after 10-day incubation at 33°C on 7H10 agar. (Q–S) 5 dpi bacterial burdens of larvae infected in the caudal vein with ::*erp^Mtb^*, *erp*::Tn,::*erp*^Δ*R*^, ::*erp*^Δ*N*^, and ::*erp*^Δ*C*^. (N–S) Representative of at least 3 independent experiments. (Q–S) Approximate infection CFUs listed in Table S5. Symbols represent values from individual animals; horizontal lines, mean values; error bars, SD; statistical analyses, one-way ANOVA with Tukey’s post-test, ****p<0.0001.

To dissect the contribution of each of these regions to Erp localization, we generated truncations of Erp. We deleted, respectively, the N-terminal region (while retaining the signal sequence) (ErpΔN), the repeat region (ErpΔR) and the C-terminal region (ErpΔC) (Fig. 4D). We fused mScarlet2-I to the C terminus of each to generate ErpΔN-Scarlet, ErpΔR-Scarlet and ErpΔC-Scarlet and expressed these constructs in *erp* mutant Mm. ErpΔR-Scarlet had the same localization as full-length Erp, at the new poles and septum (Fig. 4 E–G; Movie S3). Meanwhile ErpΔN-Scarlet was diffusely distributed similar to ErpΔS-Scarlet with only weak septal and polar localization (compare Figs. 2 H–J and 4 H–J; Movies S2 and S4). ErpΔC-Scarlet showed an intermediate pattern, diffusely distributed but with some enrichment at the new poles and septum (Fig. 4 K–M; Movie S5). Thus, Erp-N and Erp-C are required for Erp’s normal septal and polar localization, whereas Erp-R is dispensable.

To determine whether septal localization and barrier function are linked, we tested ErpΔN, ErpΔR and ErpΔC (Fig. 4D) for antibiotic resistance. ErpΔR did not have any increased antibiotic susceptibility whereas ErpΔN and ErpΔC did (Fig. 4 N–P). Moreover, expressing secreted Erp-N or Erp-C alone did not reverse antibiotic susceptibilities of the *erp* mutant (Fig. S5A). Thus, Erp-R is also dispensable for antibiotic resistance as it is for septal localization. Finally, we replaced consecutive 15-residue amino acid segments with alanine residues throughout Erp and used these constructs to complement the *erp* mutant. As expected, the construct with a mutated signal sequence did not restore antibiotic resistance (Fig. S5B). To our surprise, however, all remaining constructs were able to completely restore antibiotic resistance, except for two N-terminal substituted constructs which were reduced twofold (Fig. S5B). Together, these findings have multiple implications. First, only Erp-N and Erp-C are required for normal localization and antibiotic resistance whereas Erp-R is dispensable for both. These results link Erp’s septal localization to its barrier function. However, the residual septal and polar localization of ErpΔN and ErpΔC despite their antibiotic hypersusceptibility suggests that either a greater degree of localization is required for barrier function or they contribute to barrier function beyond their role in localization. Second, the findings that neither Erp-N nor Erp-C alone can mediate barrier function, whereas the two together can do so even in the absence of Erp-R, suggest that the contribution by Erp-R is not required for this function. Finally, the finding that individual 15-residue alanine substitutions outside the signal sequence do not affect antibiotic resistance suggests that barrier function is more dependent on the presence of both termini than on the integrity of any individual tested segment. This is consistent with a structural role for the termini or with multiple, potentially redundant interactions with envelope constituents.

### Erp exerts a barrier-independent virulence function with contributions from Erp-R, Erp-N and Erp-C

Is Erp’s role in virulence via strengthening the permeability barrier? If so, we might expect that Erp-N and Erp-C, but not Erp-R should mediate virulence. However, we found that ErpΔN, ErpΔC and ErpΔR mutants were each attenuated for virulence (Fig. 4 Q–S). The attenuation of ErpΔR shows that Erp has a virulence function separable from its barrier function, as judged by antibiotic resistance. The attenuation of ErpΔN and ErpΔC could reflect their barrier defects alone, or these termini may also contribute to virulence beyond this role. To further test this, we assessed four *erp* mutant Mm strains complemented with the alanine substitution constructs: one in the signal sequence, which compromised antibiotic resistance, and one each in Erp-N, Erp-R and Erp-C, which did not (Fig. S5B). All four constructs impaired virulence (Fig. 5). These findings confirm that Erp exerts a barrier-independent virulence function and show that this function is not restricted to Erp-R but also involves Erp-N and Erp-C. Moreover, they show that there are sequence requirements for Erp-N and Erp-C to mediate virulence which are more stringent than those for antibiotic resistance. Notably, the substitution in Erp-R indicates that the repeat region contributes to virulence not only through its presence but also through its sequence.

**Fig. 5.**
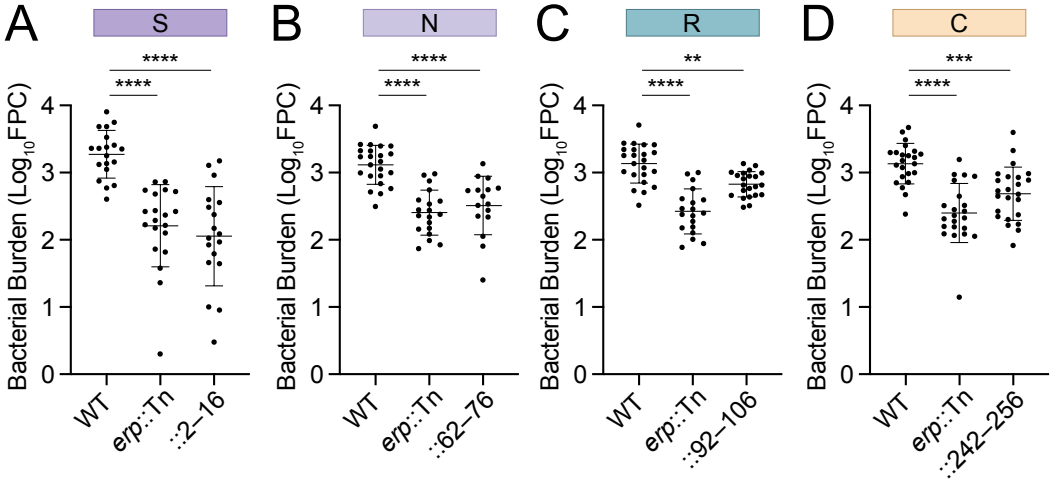
Sequence specific contributions of Erp-N, Erp-R and Erp-C to barrier-independent virulence. (A–D) 5 dpi bacterial burdens in larvae infected in the caudal vein with WT, *erp*::Tn, and ::*erp^Mtb^* where designated residues were swapped to alanines. Symbols represent values from individual animals; horizontal lines, mean values; error bars, SD; statistical analyses, one-way ANOVA with Tukey’s post-test, **p<0.01, ***p<0.001, ****p<0.0001.

### Mycobacterial pathogens have each optimized Erp-R for virulence

Erp-R’s interspecies variability and our finding that Erp-R is required for virulence raised the question of whether Erp-R had evolved in Mtb and Mm to optimize this virulence function. If so, then Erp proteins with divergent Erp-R should not fully restore the virulence of the Mm *erp* mutant. We had already shown that Mtb Erp which has one of the most similar Erp-R to that of Mm (76% sequence similarity) restores *erp* mutant Mm virulence (Fig. S1E). We now complemented *erp* mutant Mm with two divergent *erp* genes, one from *M. smegmatis* (a saprophyte) and one from *M. leprae* (an obligate human pathogen that requires macrophage infection for virulence) (Fig. 6A). *M. smegmatis* Erp-R is more divergent from that of Mtb with 51% similarity and is one of the longest with 21 repeats (versus 11 in Mtb) while *M. leprae* Erp-R is the shortest (4 repeats) and the most dissimilar from that of Mtb with 37% similarity (Fig. 4 A and B). Similar to the finding with ErpΔR, *erp* mutant Mm complemented with *M. smegmatis* or *M. leprae* Erp had no discernible barrier defect as judged by antibiotic susceptibility (Fig. 6B). However, both strains were attenuated for virulence (Fig. 6C). To test whether the differences in Erp-R were responsible for this defect, we complemented Mm *erp* mutants with Mtb Erp derivatives in which Erp-R was swapped with either Erp-R from *M. smegmatis* (ErpΔR-Ms-R) or *M. leprae* (ErpΔR-Ml-R) (Fig. 6D). These strains were also attenuated while having no discernible change in antibiotic susceptibility (Fig. 6 E and F). These findings suggest that Erp-R is not freely interchangeable between species for its virulence function, even when flanked by Mtb Erp-N and Erp-C. They are consistent with Mtb and Mm having evolved Erp-R to optimize its contribution to virulence. Because *M. leprae* is a bona fide human pathogen, our finding that it failed to fully complement Mm virulence suggests that each mycobacterial pathogen has optimized Erp-R to best execute their virulence.

**Fig. 6.**
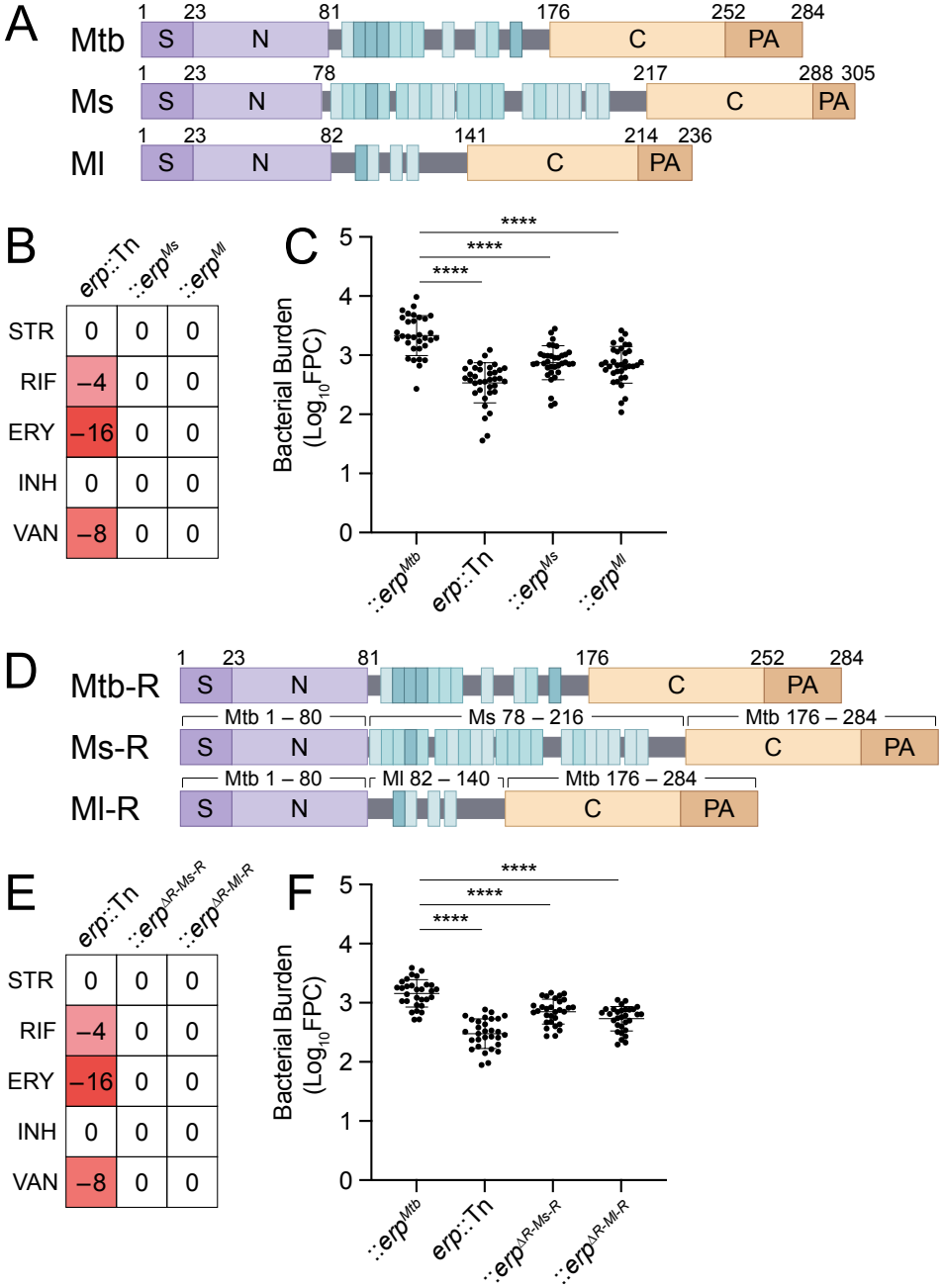
Mtb has evolved the central repeat region of Erp to optimize its virulence. (A) Schematic of Mtb, *M. smegmatis* and *M. leprae* Erp. PGLTS repeats marked in blue. Dark blue = PGLTS, mid-tone blue = one amino acid change, pale blue = two amino acid changes. (B) Fold change in MICs for Mm strains relative to ::*erp^Mtb^* determined after 10-day incubation at 33°C on 7H10 agar. (C) 5 dpi bacterial burdens in larvae infected in the caudal vein with ::*erp^Mtb^*,*erp*::Tn, ::*erp^Ms^* and ::*erp^Ml^*. (D) Schematic of Mtb ErpΔR with Mtb Erp-R, *M. smegmatis* Erp-R or *M. leprae* Erp-R. (E) Fold change in MIC relative to ::*erp^Mtb^*. (F) 5 dpi bacterial burdens of larvae infected in the caudal vein with *erp*::Tn, ::*erp^Mtb^*, ::*erp*^Δ*R-Ms-R*^, and ::*erp*^Δ*R-Ml-R*^ Mm. All data representative of 3 independent experiments. (C and F) Approximate infection CFUs listed in Table S5. Symbols represent values from individual animals; horizontal lines, mean values; error bars, SD; statistical analyses, one-way ANOVA with Tukey’s post-test, ****p<0.0001.

## DISCUSSION

Despite research efforts over the 28 years since Erp was identified as a virulence factor, its role in virulence has remained elusive. Difficulties associated with biochemical and structural characterization of disordered proteins have contributed to our lack of understanding. Compounding this problem, mass spectrometry studies of Mtb have failed to identify Erp (57–64), likely because it has a paucity of lysine and arginine residues, required for trypsin cleavage, which is typically used to digest proteins for mass spectrometry (65). Finally, Erp’s ubiquity across mycobacterial species means it is not a “classical” virulence factor specifically acquired for pathogenicity (8), making its role in virulence yet more difficult to discern.

There were two essential questions around Erp’s mechanism of virulence. The first was which cellular localization of Erp is responsible. Erp had been found in three different compartments, and plausible models had been suggested for how each of these might contribute to virulence. We show that Erp is predominantly localized to the cell wall/mycomembrane and this localization is required for mycobacterial growth in macrophages, which we find accounts for Erp’s contribution to virulence. The failure of wild-type bacteria to rescue the *erp* mutant even within the same macrophage further suggests that Erp acts in a bacterium-intrinsic manner, lending further support to the idea that cell/wall mycomembrane localized Erp effects virulence. Envelope localization seemed to answer the second question, i.e., Erp’s effect on virulence is through strengthening the cell wall/mycomembrane permeability barrier, as suggested by the increased susceptibilities of the *erp* mutant to multiple, diverse antibiotics (10). Our work shows that Erp’s contribution to virulence is separable from its contribution to its barrier function as judged by antibiotic resistance even though both stem from its cell wall/mycomembrane localization. In fact, in vitro assays of membrane permeability to small molecules and hydrophobic antibiotics do not always predict intracellular survival and virulence; Ag85C and LysX mutants are differentially sensitive to these but are largely not attenuated for virulence (12, 66). Therefore, a permeability defect is not sufficient to cause attenuation.

We were able to separate Erp’s virulence and barrier functions by showing that ErpΔR displays normal localization and barrier function but is attenuated. These findings are in themselves intriguing for two reasons. From sequence analysis and structure predictions, Erp-R appears to be a flexible linker for the N and C termini and is highly variable between species. What could explain our finding that Erp-R has no effect on antibiotic resistance but a substantial effect on virulence? Since ErpΔR retains normal septal and polar localization, Erp-R’s role in virulence cannot simply be to target the termini to these sites. One possibility is that Erp-R provides the spacing or conformational freedom for the termini to form a functional interface specifically required for virulence. Alternatively, it may itself interact with distinct partners. The finding that alanine substitutions in Erp-N and Erp-C impair virulence but not antibiotic resistance are also consistent with the termini participating in virulence through a function separable from their contribution to the measured barrier phenotype. Second, our finding that Erp’s specific role in virulence is to promote survival and growth in macrophages suggests that it enhances bacterial fitness against macrophage defenses. Erp could influence cell envelope permeability to specific macrophage antimicrobial effectors, either acting alone or through interactions with other cell wall/mycomembrane components. Consistent with this possibility, *erp* mutant Mtb has increased sensitivity to reactive oxygen species (67), a primary macrophage antimicrobial effector. Alternatively, Erp could promote growth within macrophages so that replication exceeds killing. The finding that *erp* mutants grow normally in axenic culture (5, 10) shows that Erp is not integral to cell elongation or division but it may play an ancillary role, akin to ZapE, a divisome protein in *E. coli* required specifically for in vivo growth (68). These two possibilities are not mutually exclusive.

Our work additionally shows that Erp is localized to the division septum and newly-formed poles and links this to its barrier function. How might this localization be linked to its barrier function? The requirement for both termini regardless of the intervening repeat region, coupled with the tolerance of barrier function to individual alanine substitutions throughout mature Erp, suggests that this function may depend on the overall architecture of the termini or on multiple partially redundant interactions. The absence of detectable gross changes in lipid composition or envelope ultrastructure in the *erp* mutant suggests that Erp may act through more subtle changes in envelope organization. Specifically, at the septum or nascent pole, Erp may act during cell division to directly stabilize the positioning of cell wall components, either lipids such as mycolic acids or carbohydrates such as peptidoglycan and arabinogalactan, essentially serving as “mortar” for these “bricks”. Alternatively, Erp may act as a scaffold to co-ordinate construction or resolution of the septum/cell envelope and in its absence these processes may be dysregulated, thereby altering the composition of carbohydrate components. Consistent with either of these possibilities, *erp* mutants share barrier permeability defects with mutants in the synthesis of mycomembrane lipids and in peptidoglycan synthesis and cleavage, and arabinogalactan synthesis (10, 29, 30, 69–72).

Finally, our findings raise questions about the evolution of Erp’s functions. Erp is mycobacterium-specific but given that it is present in all mycobacteria, most of which are poorly pathogenic, it does not appear to have evolved specifically for virulence. Certainly, its barrier function is consistent with a general role in environmental fitness. This then raises the question of the function of Erp-R. What is Erp-R’s role, if it does not affect barrier function (at least as judged by antibiotic susceptibilities)? Perhaps it facilitates or fine-tunes additional functions of the termini that contributes to environmental fitness, although what this function might be remains unclear. The tolerance of barrier function but not virulence to local sequence substitutions in the conserved termini raises the possibility that their sequence conservation reflects, in part, their role in this additional function. Likewise, the finding that the divergent repeat regions of *M. smegmatis* and *M. leprae* can substitute in Mm for barrier function but not virulence shows that Erp-R is not freely interchangeable between species. We speculate that Erp-R has co-evolved with the termini or with other mycobacterial envelope components to optimize the configuration of the termini for their virulence function in pathogens. Whether the length or sequence of Erp-R, or both, determines this compatibility remains to be established.

In conclusion, this work furthers our understanding of Erp’s localization and function while raising new questions about whether and how its localization during division contributes to barrier function and how it promotes virulence. Notwithstanding these open questions, Erp’s cell envelope localization, antigenicity (3, 4) and requirement for virulence from early in infection (5, 10) make it an attractive candidate for inclusion in TB vaccines.

## METHODS

Methods for all procedures are detailed in full in the Supporting Information, Extended Methods.

### Bacterial Strains

Mycobacterial strains were cultured either on solid 7H10 medium supplemented with 10% v/v Sodium Oleate-Albumin-Dextrose-Saline (OADS) or in Middlebrook 7H9 broth supplemented with 10% v/v OADS, 0.2% glycerol, ± 0.05% Tween®-80 as appropriate, and with 25 μg/mL kanamycin or 50 μg/mL hygromycin B as appropriate. The *blaC*::Tn (MMAR_3050::Tn17192), *erp*::Tn (MMAR_5374::Tn2912) and *Rv2212*::Tn (MMAR_3257::Tn17423) Mm strains were isolated from a transposon library generated in the M strain (21) and the *hyg* cassette removed using pJKS84. Cultures were grown without shaking at 33°C.

### DNA Constructs

Plasmid constructs generated in this study (Table S2) and the oligonucleotides used (Table S3) are listed SI Appendix. GenBank files for the plasmid constructs are available at https://doi.org/10.5281/zenodo.21264363. Details of plasmid construction are given in SI Appendix.

### MIC Assay

The agar dilution method was used to determine the MIC for each strain as previously described (30).

### Mycobacterial Envelope Fractionation

Fractionation of mycobacteria was performed by combining various previously described methods (61, 64, 73–75).

### Fish Husbandry

Zebrafish husbandry and experiments were performed in compliance with guidelines from the UK Home Office. Lines were maintained in buffered reverse osmotic water systems. Fish were fed twice daily a combination of dry feed and brine shrimp and were exposed to a 14-hour light, 10-hour dark cycle to maintain proper circadian conditions.

### Larval Injections

Infections were performed as previously described (76). From 24 hours post fertilization, embryos were kept in 0.5× E2 media (7.5 mM NaCl, 0.25 mM KCl, 0.5 mM MgSO_4_, 75 µM KH_2_PO_4_, 25 µM Na_2_HPO_4_, 0.5 mM CaCl_2_, 0.35 mM NaHCO_3_, pH 7.4) containing 0.003% 1-phenyl-2-thiourea (PTU) (Sigma).

### Imaging of Zebrafish

Quantification of bacterial burdens was performed at indicated days post infection (dpi) as previously described (76).

### Infectivity Assay

Establishment of infection was measured as previously described (16).

### Sequence Alignment and Similarity

Sequences were MUSCLE aligned using SnapGene. Signal sequence (amino acids 2– 22), N-terminal region (amino acids 23–80), repeat region (amino acids 81–175), conserved C-terminal region (amino acids 176–251), and variable C-terminal region (amino acids 252–284) in different species were determined by residue alignment with those defined for Mtb. Similarity to Mtb was determined using EMBOSS Needle Pairwise Sequence Alignment (77).

### Time-Lapse Confocal Microscopy

Erp-Scarlet strains were cultured in 7H9+OADS (without Tween) to mid-log (OD_600_ = 0.5–0.8). Bacteria were washed and resuspended with 7H9+OADS. 5 mL of bacterial culture was aspirated 20 times with a syringe fitted with an 18G × 1.5“ blunt needle and then centrifuged at 100 × g for 10 minutes at RT to remove clumps. The supernatant was collected, concentrated and resuspended in 7H9+OADS. 5 µL of this suspension was spotted onto a 1% agarose pad made with 7H9+OADS + hygromycin. Time-lapse confocal imaging was conducted on an upright ZEISS LSM 710 laser scanning confocal microscope (Carl Zeiss Microscopy) equipped with 405, 458, 488, 514, 561, 594, and 633 nm laser lines by adapting a previously described protocol (41). Images were collected using a 63× Plan-Apochromat oil-immersion objective (Numerical Aperture 1.4, Working Distance 0.19 mm). Fluorescence emission was detected using spectral detectors with acquisition settings optimized for each strain. Images were acquired every 15 min using ZEN software (Carl Zeiss Microscopy).

### Erp Localization Analysis

Time-lapse image stacks were registered to correct for drift and, where necessary, cropped to remove edge artifacts prior to further processing. Individual bacteria were segmented manually in Fiji, and the resulting regions of interest were tracked across the cell cycle and saved as frame-tagged ROI sets, with one ROI series defined per bacterium of interest spanning from its birth (the last pre-division frame of the mother cell, used to assign the new pole) to its own division. Downstream quantification was performed using a custom Python pipeline. For each, the fluorescence stack was cropped to the bacterium, background-subtracted (per-frame median of non-bacterial pixels) and the segmentation mask was lightly eroded to correct for over-segmentation.

Bacteria were computationally straightened along their medial axis, oriented from the old to the new pole, and the straightened fluorescence was mildly Gaussian-smoothed to reduce pixel noise. To enable comparison across bacteria, each cell was resized to a common pole-aware reference geometry and its timeline normalized to relative cell-cycle progression (0–100%, from birth to division). Intensity was retained on a fixed, background-subtracted scale rather than normalized per bacterium, to preserve cell-cycle-dependent changes in reporter expression. Reporter localization and intensity were quantified along the axis and within defined polar and mid-cell (septal) regions and were averaged across multiple bacteria with associated measures of spread. Length, lifespan, and deviation from the medial axis were quantified in parallel from the same segmentations.

### Data, Materials, and Software Availability

All unique reagents generated in this study are available without restriction from the corresponding author.

## Acknowledgements

We thank William Conrad, Brendan Cormack, Paul Edelstein, Adam Fountain, Antonio Pagán, and Mark Troll for assistance, advice and discussion, Christine Cosma for generation of the transposon library, Brendan Cormack, Paul Edelstein, Adam Fountain, and Bart Hoogenboom for critical review. We thank the MRC LMB Cryo-EM Facility and Media Kitchen for support. This work was supported by a Wellcome Trust Principal Research Fellowship (223103/Z/21/Z) and the NIH (R01 AI054503) (L.R.). The content is solely the responsibility of the authors and does not necessarily represent the official views of the NIH. J.K.S. was supported by a Wellcome Trust PhD Studentship (105388/Z/14/Z). K.J. was supported by the Swiss National Foundation (SNSF) through a Postdoc Mobility Fellowship (P500PB_225494) and by a European Molecular Biology Organization Postdoctoral Fellowship (ALTF 1283-2025). This work was supported by the Medical Research Council, as part of UK Research and Innovation (Programme MC_UP_1201/31 to T.A.M.B.). T.A.M.B. would like to thank the European Molecular Biology Organization, the Wellcome Trust (225317/Z/22/Z), and the Lister Institute for Preventative Medicine for support. For open access, the authors have applied a CC BY public copyright license to any Author Accepted Manuscript version arising from this submission. This work is licensed under a Creative Commons Attribution 4.0 International License.

## Author Contributions

J.K.S. and L.R. conceived and designed the project; J.K.S., K.J., J.B., A.S., and S.S.G. performed research; J.K.S., K.J., J.B., S.S.G, G.S.B, T.A.M.B., and L.R. designed experiments and analyzed data; and J.K.S. and L.R. wrote the paper with comments from all authors.

## REFERENCES

1. F. X. Berthet et al., Characterization of the Mycobacterium tuberculosis erp gene encoding a potential cell surface protein with repetitive structures. Microbiology (Reading) 141 **( Pt** **9**), 2123–2130 (1995).

2. E. M. Lim et al., Identification of mycobacterium tuberculosis DNA sequences encoding exported proteins by using phoA gene fusions. J Bacteriol 177, 59–65 (1995).

3. B. J. Cherayil, R. A. Young, A 28-kDa protein from Mycobacterium leprae is a target of the human antibody response in lepromatous leprosy. J Immunol 141, 4370–4375 (1988).

4. F. Bigi, A. Alito, J. C. Fisanotti, M. I. Romano, A. Cataldi, Characterization of a novel Mycobacterium bovis secreted antigen containing PGLTS repeats. Infect Immun 63, 2581–2586 (1995).

5. F. X. Berthet et al., Attenuation of virulence by disruption of the Mycobacterium tuberculosis erp gene. Science 282, 759–762 (1998).

6. L. de Mendonca-Lima et al., Erp, an extracellular protein family specific to mycobacteria. Microbiology (Reading) 147, 2315–2320 (2001).

7. C. J. Cambier, S. Falkow, L. Ramakrishnan, Host evasion and exploitation schemes of Mycobacterium tuberculosis. Cell 159, 1497–1509 (2014).

8. L. Ramakrishnan, Mycobacterium tuberculosis pathogenicity viewed through the lens of molecular Koch’s postulates. Curr Opin Microbiol 54, 103–110 (2020).

9. F. T. Subtil et al., A macroevolution-inspired approach to reveal novel antibiotic resistance mechanisms. Elife 13 (2026).

10. C. L. Cosma, K. Klein, R. Kim, D. Beery, L. Ramakrishnan, Mycobacterium marinum Erp is a virulence determinant required for cell wall integrity and intracellular survival. Infect Immun 74, 3125–3133 (2006).

11. D. Kocincova, B. Sonden, L. de Mendonca-Lima, B. Gicquel, J. M. Reyrat, The Erp protein is anchored at the surface by a carboxy-terminal hydrophobic domain and is important for cell-wall structure in Mycobacterium smegmatis. FEMS Microbiol Lett 231, 191–196 (2004).

12. O. H. Vandal, L. M. Pierini, D. Schnappinger, C. F. Nathan, S. Ehrt, A membrane protein preserves intrabacterial pH in intraphagosomal Mycobacterium tuberculosis. Nat Med 14, 849–854 (2008).

13. S. Li et al., CRISPRi chemical genetics and comparative genomics identify genes mediating drug potency in Mycobacterium tuberculosis. Nat Microbiol 7, 766–779 (2022).

14. D. Kocincova et al., The hydrophobic domain of the Mycobacterial Erp protein is not essential for the virulence of Mycobacterium tuberculosis. Infect Immun 72, 2379–2382 (2004).

15. A. A. Ganaie et al., Interaction of Erp Protein of Mycobacterium tuberculosis with Rv2212 Enhances Intracellular Survival of Mycobacterium smegmatis. J Bacteriol 198, 2841–2852 (2016).

16. C. J. Cambier, S. M. O’Leary, M. P. O’Sullivan, J. Keane, L. Ramakrishnan, Phenolic Glycolipid Facilitates Mycobacterial Escape from Microbicidal Tissue-Resident Macrophages. Immunity 47, 552–565 e554 (2017).

17. C. J. Cambier et al., Mycobacteria manipulate macrophage recruitment through coordinated use of membrane lipids. Nature 505, 218–222 (2014).

18. H. Clay et al., Dichotomous role of the macrophage in early Mycobacterium marinum infection of the zebrafish. Cell Host Microbe 2, 29–39 (2007).

19. W. H. Conrad et al., Mycobacterial ESX-1 secretion system mediates host cell lysis through bacterium contact-dependent gross membrane disruptions. Proc Natl Acad Sci U S A 114, 1371–1376 (2017).

20. J. M. Davis, L. Ramakrishnan, The role of the granuloma in expansion and dissemination of early tuberculous infection. Cell 136, 37–49 (2009).

21. S. Levitte et al., Mycobacterial Acid Tolerance Enables Phagolysosomal Survival and Establishment of Tuberculous Infection In Vivo. Cell Host Microbe 20, 250–258 (2016).

22. H. E. Volkman et al., Tuberculous granuloma induction via interaction of a bacterial secreted protein with host epithelium. Science 327, 466–469 (2010).

23. C. L. Cosma, D. R. Sherman, L. Ramakrishnan, The secret lives of the pathogenic mycobacteria. Annu Rev Microbiol 57, 641–676 (2003).

24. C. C. Shepard, Growth characteristics of tubercle bacilli and certain other mycobacteria in HeLa cells. J Exp Med 105, 39–48 (1957).

25. C. E. Shiau, Z. Kaufman, A. M. Meireles, W. S. Talbot, Differential requirement for irf8 in formation of embryonic and adult macrophages in zebrafish. PLoS One 10, e0117513 (2015).

26. A. J. Pagan et al., Myeloid Growth Factors Promote Resistance to Mycobacterial Infection by Curtailing Granuloma Necrosis through Macrophage Replenishment. Cell Host Microbe 18, 15–26 (2015).

27. J. R. McCann, J. A. McDonough, M. S. Pavelka, M. Braunstein, Beta-lactamase can function as a reporter of bacterial protein export during Mycobacterium tuberculosis infection of host cells. Microbiology (Reading) 153, 3350–3359 (2007).

28. F. Wang, C. Cassidy, J. C. Sacchettini, Crystal structure and activity studies of the Mycobacterium tuberculosis beta-lactamase reveal its critical role in resistance to beta-lactam antibiotics. Antimicrob Agents Chemother 50, 2762–2771 (2006).

29. L. D. McDonough et al., An activator of a two-component system controls cell separation and intrinsic drug resistance in Mycobacterium tuberculosis. Proc Natl Acad Sci U S A 123, e2519608123 (2026).

30. L. Y. Gao et al., Requirement for kasB in Mycobacterium mycolic acid biosynthesis, cell wall impermeability and intracellular survival: implications for therapy. Mol Microbiol 49, 1547–1563 (2003).

31. S. E. Manzoor, P. A. Lambert, P. A. Griffiths, M. J. Gill, A. P. Fraise, Reduced glutaraldehyde susceptibility in Mycobacterium chelonae associated with altered cell wall polysaccharides. J Antimicrob Chemother 43, 759–765 (1999).

32. M. S. Glickman, J. S. Cox, W. R. Jacobs, Jr., A novel mycolic acid cyclopropane synthetase is required for cording, persistence, and virulence of Mycobacterium tuberculosis. Mol Cell 5, 717–727 (2000).

33. J. S. Cox, B. Chen, M. McNeil, W. R. Jacobs, Jr., Complex lipid determines tissue-specific replication of Mycobacterium tuberculosis in mice. Nature 402, 79–83 (1999).

34. W. Steenken, Lysis of Tubercle Bacilli in Vitro. Proceedings of the Society for Experimental Biology and Medicine 33, 253–255 (1935).

35. A. Bhatt et al., Deletion of kasB in Mycobacterium tuberculosis causes loss of acid-fastness and subclinical latent tuberculosis in immunocompetent mice. Proc Natl Acad Sci U S A 104, 5157–5162 (2007).

36. C. Vilcheze, L. Kremer, Acid-Fast Positive and Acid-Fast Negative Mycobacterium tuberculosis: The Koch Paradox. Microbiol Spectr 5 (2017).

37. D. Koch-Weser, W. R. Barclay, R. H. Ebert, The influence of isoniazid and streptomycin on acid-fastness, tetrazolium reduction, growth, and survival of tubercle bacilli. Am Rev Tuberc 71, 556–565 (1955).

38. D. Barkan, D. Hedhli, H. G. Yan, K. Huygen, M. S. Glickman, Mycobacterium tuberculosis lacking all mycolic acid cyclopropanation is viable but highly attenuated and hyperinflammatory in mice. Infect Immun 80, 1958–1968 (2012).

39. D. Barkan, Z. Liu, J. C. Sacchettini, M. S. Glickman, Mycolic acid cyclopropanation is essential for viability, drug resistance, and cell wall integrity of Mycobacterium tuberculosis. Chem Biol 16, 499–509 (2009).

40. A. J. Fountain et al., Structural and functional analysis of the Mycobacterium tuberculosis MmpS5L5 efflux pump presages increased bedaquiline resistance. Proc Natl Acad Sci U S A 122, e2516660122 (2025).

41. K. Jungfer, L. Ramakrishnan, T. A. M. Bharat, Acquisition of phthiocerol dimycocerosates enabled extension of fused mycomembranes for cellular cording in *Mycobacterium tuberculosis*. *bioRxiv* 10.64898/2026.11.24.769003, 2026.2011.2024.769003 (2026).

42. E. A. Campbell et al., Structural mechanism for rifampicin inhibition of bacterial rna polymerase. Cell 104, 901–912 (2001).

43. F. Schlunzen et al., Structural basis for the interaction of antibiotics with the peptidyl transferase centre in eubacteria. Nature 413, 814–821 (2001).

44. A. Z. Sahalan, R. A. Dixon, Role of the cell envelope in the antibacterial activities of polymyxin B and polymyxin B nonapeptide against Escherichia coli. Int J Antimicrob Agents 31, 224–227 (2008).

45. C. Borrelli et al., Polymyxin B lethality requires energy-dependent outer membrane disruption. Nat Microbiol 10, 2919–2933 (2025).

46. P. E. Reynolds, Structure, biochemistry and mechanism of action of glycopeptide antibiotics. Eur J Clin Microbiol Infect Dis 8, 943–950 (1989).

47. D. M. Shlaes, J. H. Shlaes, J. Davies, R. Williamson, Escherichia coli susceptible to glycopeptide antibiotics. Antimicrob Agents Chemother 33, 192–197 (1989).

48. A. Mychack et al., A synergistic role for two predicted inner membrane proteins of Escherichia coli in cell envelope integrity. Mol Microbiol 111, 317–337 (2019).

49. E. Cascales, A. Bernadac, M. Gavioli, J. C. Lazzaroni, R. Lloubes, Pal lipoprotein of Escherichia coli plays a major role in outer membrane integrity. J Bacteriol 184, 754–759 (2002).

50. E. Cascales, M. Gavioli, J. N. Sturgis, R. Lloubes, Proton motive force drives the interaction of the inner membrane TolA and outer membrane pal proteins in Escherichia coli. Mol Microbiol 38, 904–915 (2000).

51. K. Soetaert et al., Increased Vancomycin Susceptibility in Mycobacteria: a New Approach To Identify Synergistic Activity against Multidrug-Resistant Mycobacteria. Antimicrob Agents Chemother 59, 5057–5060 (2015).

52. H. J. Nilsson et al., An unusual genetic switch controls Mycobacterium avium pathogenesis, antibiotic resistance and colony morphology. *bioRxiv* 10.1101/2025.07.28.667291 (2025).

53. D. Bertoni et al., AlphaFold Protein Structure Database 2025: a redesigned interface and updated structural coverage. Nucleic Acids Res 54, D358–D362 (2026).

54. J. Jumper et al., Highly accurate protein structure prediction with AlphaFold. Nature 596, 583–589 (2021).

55. G. Erdos, N. Deutsch, Z. Dosztanyi, AIUPred - Binding: Energy Embedding to Identify Disordered Binding Regions. J Mol Biol 437, 169071 (2025).

56. G. Erdos, Z. Dosztanyi, AIUPred: combining energy estimation with deep learning for the enhanced prediction of protein disorder. Nucleic Acids Res 52, W176–W181 (2024).

57. C. Bell, G. T. Smith, M. J. Sweredoski, S. Hess, Characterization of the Mycobacterium tuberculosis proteome by liquid chromatography mass spectrometry-based proteomics techniques: a comprehensive resource for tuberculosis research. J Proteome Res 11, 119–130 (2012).

58. G. A. de Souza, N. A. Leversen, H. Malen, H. G. Wiker, Bacterial proteins with cleaved or uncleaved signal peptides of the general secretory pathway. J Proteomics 75, 502–510 (2011).

59. N. Jaisinghani et al., Proteomics from compartment-specific APEX2 labeling in Mycobacterium tuberculosis reveals Type VII secretion substrates in the cell wall. Cell Chem Biol 31, 523–533 e524 (2024).

60. H. Malen, S. Pathak, T. Softeland, G. A. de Souza, H. G. Wiker, Definition of novel cell envelope associated proteins in Triton X-114 extracts of Mycobacterium tuberculosis H37Rv. BMC Microbiol 10, 132 (2010).

61. K. G. Mawuenyega et al., Mycobacterium tuberculosis functional network analysis by global subcellular protein profiling. Mol Biol Cell 16, 396–404 (2005).

62. L. M. Wolfe, S. B. Mahaffey, N. A. Kruh, K. M. Dobos, Proteomic definition of the cell wall of Mycobacterium tuberculosis. J Proteome Res 9, 5816–5826 (2010).

63. Y. Xiong, M. J. Chalmers, F. P. Gao, T. A. Cross, A. G. Marshall, Identification of Mycobacterium tuberculosis H37Rv integral membrane proteins by one-dimensional gel electrophoresis and liquid chromatography electrospray ionization tandem mass spectrometry. J Proteome Res 4, 855–861 (2005).

64. L. Chiaradia et al., Dissecting the mycobacterial cell envelope and defining the composition of the native mycomembrane. Sci Rep 7, 12807 (2017).

65. L. Tsiatsiani, A. J. Heck, Proteomics beyond trypsin. FEBS J 282, 2612–2626 (2015).

66. M. Jackson et al., Inactivation of the antigen 85C gene profoundly affects the mycolate content and alters the permeability of the Mycobacterium tuberculosis cell envelope. Mol Microbiol 31, 1573–1587 (1999).

67. M. A. Forrellad et al., Rv2617c and P36 are virulence factors of pathogenic mycobacteria involved in resistance to oxidative stress. Virulence 10, 1026–1033 (2019).

68. B. S. Marteyn et al., ZapE is a novel cell division protein interacting with FtsZ and modulating the Z-ring dynamics. mBio 5, e00022–00014 (2014).

69. J. He et al., EmbB and EmbC regulate the sensitivity of Mycobacterium abscessus to echinomycin. mLife 3, 459–470 (2024).

70. C. Healy, A. Gouzy, S. Ehrt, Peptidoglycan Hydrolases RipA and Ami1 Are Critical for Replication and Persistence of Mycobacterium tuberculosis in the Host. mBio 11 (2020).

71. C. V. Mulholland et al., Propionate prevents loss of the PDIM virulence lipid in Mycobacterium tuberculosis. Nat Microbiol 9, 1607–1618 (2024).

72. C. Rens et al., Effects of Lipid-Lowering Drugs on Vancomycin Susceptibility of Mycobacteria. Antimicrob Agents Chemother 60, 6193–6199 (2016).

73. P. Andersen, D. Askgaard, L. Ljungqvist, J. Bennedsen, I. Heron, Proteins released from Mycobacterium tuberculosis during growth. Infect Immun 59, 1905–1910 (1991).

74. M. Rezwan, M. A. Laneelle, P. Sander, M. Daffe, Breaking down the wall: fractionation of mycobacteria. J Microbiol Methods 68, 32–39 (2007).

75. M. Sani et al., Direct visualization by cryo-EM of the mycobacterial capsular layer: a labile structure containing ESX-1-secreted proteins. PLoS Pathog 6, e1000794 (2010).

76. K. Takaki, J. M. Davis, K. Winglee, L. Ramakrishnan, Evaluation of the pathogenesis and treatment of Mycobacterium marinum infection in zebrafish. Nat Protoc 8, 1114–1124 (2013).

77. F. Madeira et al., The EMBL-EBI Job Dispatcher sequence analysis tools framework in 2024. Nucleic Acids Res 52, W521–W525 (2024).

