## Supporting Information for "The mycobacterial virulence factor Erp makes distinct contributions to cell envelope protection and virulence"

Corresponding Author: Lalita Ramakrishnan
Email: lalitar@mrclmb.ac.uk

### Extended Methods

#### Complementation Plasmid Construction

Plasmids were constructed by Gibson Assembly, site-directed mutagenesis, IVA (1) and restriction cloning. Table S2 details cloning strategy, oligos and backbones used. Gibson Assembly was performed using the NEB Cloning Kit in half volume reactions, according to the manufacturer’s instructions. Site-directed mutagenesis was performed by back-to-back primer PCR amplification followed by single-tube phosphorylation, ligation and template digestion.

#### Electroporation of Mycobacteria

Electrocompetent mycobacteria were prepared by washing at least thrice in ice cold 10% glycerol. ~500 ng of plasmid DNA was added to 200 µL washed bacterial cell suspensions and incubated for ~2 minutes. Electroporation was carried out in a 2 mm gap cuvette with electroporation using a BTX ECM 630 electroporation system (Settings: 2.5kV, 800 Ω, 25 µF). 1 mL 7H9/OADS/Tween was added to the cuvette and incubated at 33°C for 16 hours and then plated on 7H10 + appropriate antibiotics and incubating at 33°C.

#### Single Cell Suspension Preparation

Single cell suspensions (SCS) of Mm were prepared as previously described (2) with modifications. Bacteria were grown to mid-log phase ($OD_{600}$ = 0.4–0.8). The culture was pelleted by centrifugation for 10 minutes at 3000 × g at RT and the supernatant removed. The pellet was resuspended in 10 mL 7H9+OADS (without Tween) and then aspirated and ejected 20 times using a 10 mL Luer lock syringe fitted with an 18G x 1.5" blunt needle. The bacterial suspension was then aspirated and ejected twice using a 10 mL Luer lock syringe fitted with a 27.5G × 0.5" hypodermic needle. The syringed bacterial sample was transferred to a new 50 mL conical tube and 40 mL 7H9+OADS was added and the sample mixed. Large clumps were pelleted by centrifugation for 10 minutes at 50 × g at RT. The supernatant was removed and gravity filtered through a sterile 5 µm Supor® filter (VWR) to isolate single cell bacteria. Filters were changed after filtering ~20 mL supernatant or when they became clogged. Filtrates were centrifuged at 3000 × g for 10 minutes at RT, the supernatants discarded, and the pellet resuspended in an appropriate volume (typically ~1 µL per 1 mL of original culture). SCS preps were either directly after preparing, or 5 µL aliquots were prepared and frozen at –70°C. At least 24 hours after freezing, frozen SCS preps were thawed, serially diluted and plated to enumerate CFU/µL as detailed below.

#### CFU Enumeration

CFU were enumerated as previously described (3). Bacteria were serial diluted 1 in 10 in PBS. 5 µL of each dilution was spotted onto dried 7H10+OADS plates with appropriate selection. Plates were then dried until the spotted liquid had fully evaporated and incubated at 33°C for 5 days. CFU were counted under a dissection microscope in the spot that contained 2 – 20 CFU.

#### Minimum Inhibitory Concentration Assay

The agar dilution method was used to determine the minimum inhibitory concentration (MIC) for each strain as previously described (4). Individual plates of 7H10+OADS agar were prepared (15 mL volume) with twofold dilutions of the antibiotic being tested. Plates were spotted with 5 µL of a SCS of ~1 x $10^5$ CFU/mL in duplicate and all strains were spotted onto the same plate. Plates were incubated at 33°C for 10 days. MIC was determined as the minimum concentration that prevented visible growth. Antibiotics were made up at 100× in molecular pure water, DMSO or 99.6% ethanol as indicated, and filter sterilized through a 0.2 µm filter. Streptomycin (6.4 mg/mL in water); Rifampicin (0.128 mg/mL in DMSO); Erythromycin (12.8 mg/mL in ethanol); Isoniazid (6.4 mg/mL in water); Penicillin G (128 mg/mL in water); Vancomycin (64 mg/mL in water); and Carbenicillin (12.8 mg/mL in water).

#### Mycobacterial Envelope Fractionation

Fractionation of mycobacteria was performed combining various previously described methods (5-9). 500 mL mid-log ($OD_{600} \approx 1$) bacterial cultures were pelleted and washed in PBS at 3000 × g for 10 minutes at RT. Pellets were resuspended in 50 mL Sauton’s media and incubated at 33°C for 3 days. Cell supernatants were collected by pelleting the bacteria at 3000 × g for 20 minutes at 4°C. Cell. A cOmplete™, EDTA-free Protease Inhibitor Cocktail tablet (Roche) was added to the supernatant, filtered through a 0.2 µm filter, concentrated ~200-fold with an Amicon 3-kDa centrifugal filter (Merck Millipore), and buffer exchanged into PBS to generate culture filtrate fraction. Bacterial pellets were washed twice in PBS (3000 × g, 10 minutes, RT). Bacterial pellets were resuspended 2.5 mL 0.25% Genapol X-080 (Sigma-Aldrich) and incubated for 20 minutes on a rotator at 20 rpm at RT. Bacteria were pelleted by centrifuging at 3000 × g for 20 minutes at 4°C. The supernatant was diluted to 10 mL in lysis buffer (150 mM NaCl, 20 mM Tris pH 7.4, 1 mM EDTA, 1mM DTT, cOmpleteTM, EDTA-free Protease Inhibitor Cocktail tablet [Roche]) and filtered through a 0.2 µm filter. Filtered supernatant was diluted to 300 mL in buffer, concentrated ~1000-fold with an Amicon 3-kDa centrifugal filter (Merck Millipore), and buffer exchanged into PBS to generate the capsular extract. Bacterial pellets were resuspended in PBS+0.1% Tween®-80 and pelleted at 3000 × g for 10 minutes at 4°C to wash. Bacterial pellets were resuspended in 25 mL lysis buffer and transferred to a 50 mL conical tube containing lysing Matrix B (MP Biomedicals). Bacteria were lysed using a FastPrep-24 5G bead beater (4 cycles of 6.5 m/s × 1 minute, placing the adaptor on dry ice for 5 minutes between cycles). Henceforth samples were kept on ice. Unbroken bacteria were pelleted by centrifugation at 3000 × g twice for 15 minutes at 4°C and supernatants were collected as the whole cell lysate (WCL). WCLs were centrifuged at 10,000 × g for 1 hour at 4°C. Pellets were washed with lysis buffer and resuspended in 500 µL lysis buffer to yield the cell wall/mycomembrane fraction. Supernatants were centrifuged at 27,000 × g for 1 hour at 4°C and the pellet discarded. Supernatants were centrifuged at 120,000 × g for 4 hours at 4°C. Membrane pellets were washed with lysis buffer and resuspended in 500 µL lysis buffer to yield the inner membrane fraction. Supernatants were removed and filtered through a 0.2 µm filter. Filtered supernatant was concentrated ~20 fold using an Amicon 3-kDa centrifugal filter (Merck Millipore), and buffer exchanged into PBS to generate the cytoplasmic fraction. Protein concentration was measured using BCA Protein Assay Kit (Thermo Scientific) according to the manufacturer’s instructions, using bovine serum albumin standards (Thermo Scientific) as a calibration curve.

#### Immunoblotting

Defined quantities of protein were separated by SDS/PAGE by running on 8 – 16% acrylamide gradient gels (BioRad) in a Tris-glycine running buffer system at 200 V for 40 minutes. Protein was transferred to 0.2 µm PVDF membranes (BioRad) for blotting using the BioRad Trans Blot Turbo system (BioRad) with a standard 1.3 A, 3-minute protocol. Membranes were dried and then blocked in blocking buffer (4% milk in 0.1% PBS-Tween®-20), rocking for 1 hour at RT. Membranes were then incubated with primary antibody (mouse anti-FLAG – Sigma-Aldrich) diluted 1:2,000 in blocking buffer for 1 hour at RT with shaking. Membranes were then washed five times quickly and then washed for 3 x 5 minutes in 0.1% PBS-Tween®-20. Membranes were then incubated with secondary antibody (goat anti-mouse DyLight™ 800 4× PEG conjugate – Cell Signaling Technologies) diluted 1:5,000 in blocking buffer for 1 hour at RT with shaking. Membranes were then washed five times quickly, then washed for 4 × 5 minutes in 0.1% PBS-Tween®-20, followed by five quick washes in molecular pure water. Membranes were dipped in methanol and dried at RT and imaged at 700 and 800 nm using a LI-COR Odyssey imaging system.

#### Acid-Fast Staining

Acid-fast staining was performed using the Cold Kinyoun Stain Kit (Atom Scientific) as per the manufacturer's instructions. Bacterial cultures were spotted on glass slides and heat fixed by passing through a Bunsen burner flame several times. Slides were flooded with filtered carbol fuchsin Kinyoun for 10 minutes and then washed with excess distilled water. Samples were differentiated with TB differentiator (> 97% EtOH, < 3% HCl) for ~5 seconds until no further dye rinsed out and then were then rinsed with excess distilled water. Samples were counterstained with a 1:20 dilution of methylene blue for 15 seconds and then washed with excess distilled water. Slides were air dried and imaged using a 60× objective on a Nikon Eclipse E600 upright microscope.

#### Cryo-ET Sample Preparation

Cultures were not manipulated before grid preparation. For cryo-EM grid preparation 2.5 µL of bacterial culture in 7H9+OADS was applied to a freshly glow-discharged Quantifoil R 3.5/1 Au 200 mesh grid and plunge-frozen into liquid ethane using a Vitrobot Mark IV (ThermoFisher) at 100% humidity at an ambient temperature of 10°C.

#### Cryo-ET Data Collection

Unless otherwise indicated, cryo-EM data was collected in a Titan Krios G3i microscope (ThermoFisher) operating at an acceleration voltage of 300 kV, equipped with a Quantum energy filter (slit width 80 eV) and a K3 direct electron detector (Gatan). Images were collected in counting mode at 33,000× magnification (physical pixel size of 2.659 Å). Tilt series were collected using a dose-symmetric tilt scheme as implemented in SerialEM (10), with target electron dose of 121 electrons/$Å^2$ per tilt series and defoci of 10 to -14 µm, at 2° tilt increments from -60° to 60° specimen stage tilt. Cryo-EM data for wild-type Mm was acquired on a Titan Krios G1 equipped with a BioQuantum energy filter (slit width 80 eV) and a K3 direct electron detector at a nominal magnification of 26,000× (physical pixel size 2.809 Å).

#### Tomogram Reconstruction

Tilt series alignment via tracking of gold fiducials was performed using the etomo package as implemented in IMOD (11). Tomograms were reconstructed with WBP in IMOD or SIRT in Tomo3D (12). Deconvolution of tomograms using the tom_deconv.m script was performed for visualization purposes (13). Tomograms were visualized in IMOD.

#### Subtomogram Averaging

Averaging of cell wall segments was performed in RELION4 (14). Segments along the cell envelope were manually defined in RELION, and overlapping boxes were extracted along the cell surface at various z-slices. Two-dimensional alignment and averaging of the extracted cell envelope images led to the final averages shown.

#### Larval Injections

Infections were performed as previously described (2). Staged fertilized embryos were collected and incubated at 28.5°C in fish water containing ~0.003% methylene blue with fewer than 60 embryos per petri dish. 16 – 24 hours post fertilization embryos were transferred into 0.5× E2 media (7.5 mM NaCl, 0.25 mM KCl, 0.5 mM $MgSO_4$, 75 µM $KH_2PO_4$, 25 µM $Na_2HPO_4$, 0.5 mM $CaCl_2$, 0.35 mM $NaHCO_3$, pH 7.4) containing 0.003% 1-phenyl-2-thiourea (PTU) (Sigma). 2 days post fertilization (dpf) larvae were dechorionated by tearing the chorion open using a pair of jeweler’s forceps. Larvae were anesthetized by addition of tricaine (ethyl 3-aminobenzoate methane sulfonate) (Sigma) to the 0.5× E2+PTU to a final concentration of 0.008%. Frozen SCS preps were thawed and diluted to the desired final concentration, typically 50 – 300 fluorescent bacteria per nL with 0.5% phenol red sodium salt (Sigma). Wild-type AB strain and $irf8^{st95}$ larvae (15) were infected via the caudal vein (CV) at 2 dpf. After infection, larvae were housed at 28.5°C, in 0.5× E2 media containing 0.003% PTU (Sigma) to prevent pigmentation. Numbers of animals used for each experiment were guided by pilot experiments or by past results with other bacterial mutants and/or zebrafish. On average 30 to 36 larvae per experimental condition were required to reach statistical significance.

#### Genotyping

Larvae were genotyped by high-resolution melt analysis as previously described (16). Individual larvae were boiled in HotSHOT lysis buffer (25 mM NaOH, 0.2 mM EDTA) at 96°C for 30 minutes and neutralized with HotSHOT neutralization buffer (40 mM Tris-HCl) to extract genomic DNA. 1 µL of DNA (~10 ng) was used to generate PCR amplicons using 1× Precision Melt Supermix (BioRad) (containing dNTPs, iTaqTM DNA polymerase, $MgCl_2$, EvaGreen dye, stabilizers), forward and reverse primers (final concentration 2 µM) in a 10 µL reaction. Changes in fluorescence was monitored on a CFX Connect thermocycler (BioRad) as temperature was incrementally increased. Homozygous wild type, heterozygotes, and homozygous mutants were identified based on differences in their melting curve profiles.

#### Imaging of Zebrafish

Quantification of bacterial burdens was performed at indicated days post infection (dpi) as previously described (2). Larvae were anesthetized either by addition of tricaine to a final concentration of 0.008% or cryo-anesthetized by incubating dishes on ice for less than 1 hour. Images of infected embryos were acquired with a Nikon Eclipse Ti-E inverted fluorescence microscope fitted with 4×, 10× and 20× objectives. Quantification of bacterial burdens was determined by performing fluorescence pixel counting (FPC) using Fiji (2). For laser scanning confocal microscopy, anesthetized larvae were embedded in 1.5% low-melting-point agarose on optical bottom plates (MatTek Corporation) and covered with fish water containing 0.008% tricaine. A Nikon A1 confocal microscope with a 20× Plan Apo 0.75 NA objective was used to generate 30 – 60 μm z-stacks consisting of 1.5 – 2 μm optical sections. The Galvano scanner was used for all static imaging of the CHT. Images were acquired and processed using the denoising feature in NIS Elements (Nikon).

#### Infectivity Assay

Establishment of infection was measured as previously described (17). Larvae were infected in the CV with ~1 CFU/nL and immediately scored for infectious burden on a Nikon Eclipse E600 upright microscope fitted with 10× and 20× objectives. 30 – 40 larvae with a single bacterium per larvae were selected. Larvae were scored as being infected or uninfected at 5 dpi using a Nikon Eclipse E600 upright microscope fitted with 10× and 20× objectives.

#### Intramacrophage Growth

THP-1 macrophages (ATCC) were maintained in RPMI-1640 (Sigma) supplemented with 10% heat inactivated fetal bovine serum (FBS) (Labtech), and 2 mM L-glutamine (Gibco). 72 hours prior to infection, cells were stimulated with 33 nM phorbol 12-myristate 13-acetate (Sigma) and $1 \times 10^5$ cells in antibiotic free RPMI-1640 were plated per well in a 24-well plate (Costar). After 48 hours of stimulation, the media was replaced with fresh RPMI-1640. RAW264.7 macrophages (ATCC) were maintained in DMEM (Gibco) supplemented with 10% FBS and 2 mM L-glutamine. 20 hours before infection $9.6 \times 10^4$ cells were plated per well in flat optical-bottomed 96-well plate (Costar). Macrophages were infected with approximately 0.5 multiplicity of infection (MOI) of Mm in antibiotic-free media for 2 – 4 hours. After infection media was removed and cells were washed thrice in PBS and media replaced. Before quantification cells were washed once with PBS. Bacterial burden was quantified by lysing and plating, or imaging. For lysing and plating 100 μL of molecular pure water was added to each well, incubated for 10 minutes and then 1.25× 7H9 added. Cells were removed by triturating with gentle scraping and suspensions plated for CFU enumeration. Imaging was performed on a Nikon Eclipse Ti-E inverted fluorescence microscope using the 10× objective. Fluorescence quantification of bacterial burden was assessed by FPC as previously described (2, 18).

#### Radioactive Labelling Analysis of Lipids, Fatty Acid Methyl Esters (FAMEs), and Mycolic Acid Methyl Esters (MAMEs)

Cultures were radiolabeled using [1,2-$^{14}C$] acetic acid (10 μCi, 50 to 62 mCi $mmol^{-1}$; Perkin Elmer) and incubated for 24 hours. The culture was subsequently divided into two 5-mL aliquots. Non-polar and polar lipids were extracted organic as previously described (19). The lipids (equal counts, typically 50,000 cpm) were applied to silica gel plates, and two-dimensional TLC was performed (19). To isolate combined FAMEs and MAMEs (alpha, a; methoxy, m; and keto, k), the bacteria were subjected to alkaline hydrolysis, followed by methylation as described (20). To resolve FAMEs/MAMEs equal counts of samples (25,000 cpm) were loaded to silica gel plates, and either 1D-TLC using petroleum-ether/acetone (95:5, vol/vol) or two-dimensional $Ag^+$-silica TLC was performed. For the first direction, two developments of hexane/ethyl acetate (95:5, vol/vol) were performed, and for the second direction, three developments of petroleum ether/diethyl ether (85:15 vol/vol) were performed. TLC plates were exposed by autoradiography to Kodak BioMax MR film for 2 days.

### Figures

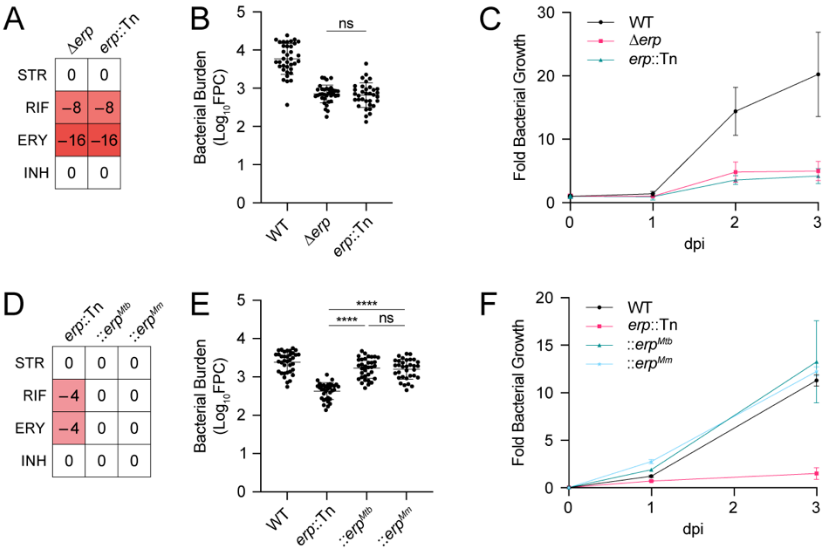


**Fig. S1.** *erp* mutants are phenotypically equivalent and Mtb and Mm Erp are functionally equivalent. *(A)* Antimicrobial MICs of WT, Δ*erp* and *erp*::Tn Mm after 10-day incubation at 33°C on 7H10 agar. STR, streptomycin; RIF, rifampicin; ERY, erythromycin; INH, isoniazid. *(B)* 5 dpi bacterial burdens in larvae infected in the caudal vein with WT, Δ*erp* and *erp*::Tn Mm. *(C)* Intramacrophage growth of Mm within THP-1 cells measured by lysing and plating for CFU counts. *(D)* Antimicrobial MICs of ::$erp^{Mtb}$ and ::$erp^{Mm}$ Mm after 10-day incubation at 33°C on 7H10 agar. *(E)* 5 dpi bacterial burdens in larvae infected in the caudal vein with WT, *erp*::Tn, ::$erp^{Mtb}$, and ::$erp^{Mm}$ Mm. *(F)* Intramacrophage growth of Mm within RAW264.7 cells as measured by bacterial fluorescence. Symbols represent values from individual animals; horizontal lines, mean values; error bars, SD; statistical analyses, one-way ANOVA with Tukey’s post-test, ns; not significant, ****$p<0.0001$.

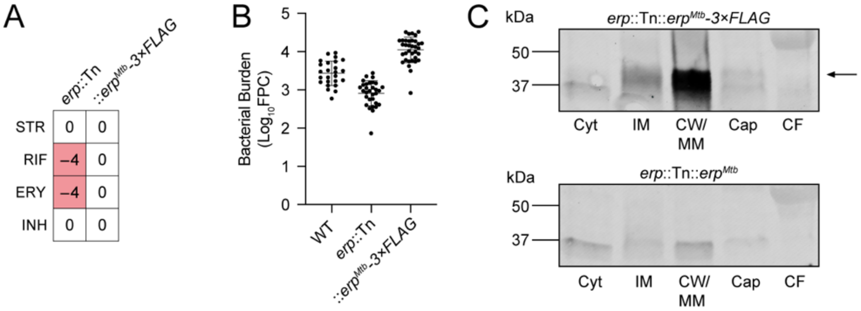


**Fig. S2.** Erp-3×FLAG is functional and predominantly localized in the cell wall/mycomembrane. *(A)* Antimicrobial MICs of WT, Δ*erp* and *erp*::Tn Mm after 10-day incubation at 33°C on 7H10 agar. STR, streptomycin; RIF, rifampicin; ERY, erythromycin; INH, isoniazid. *(B)* 5 dpi bacterial burdens in larvae infected in the caudal vein with WT, *erp*::Tn and *::erp*$^{Mtb}$*-3×FLAG* Mm. Symbols represent values from individual animals; horizontal lines, mean values; error bars, SD. *(C)* Anti-FLAG immunoblot of 50 µg protein from cytoplasm (Cyt), inner membrane (IM), cell wall/mycomembrane (CW/MM), capsule (Cap) and culture filtrates (CF) fractions of *erp*::Tn::*erp*$^{Mtb}$*-3×FLAG* and *erp*::Tn::*erp*$^{Mtb}$ Mm. Arrow indicating Erp-3×FLAG.

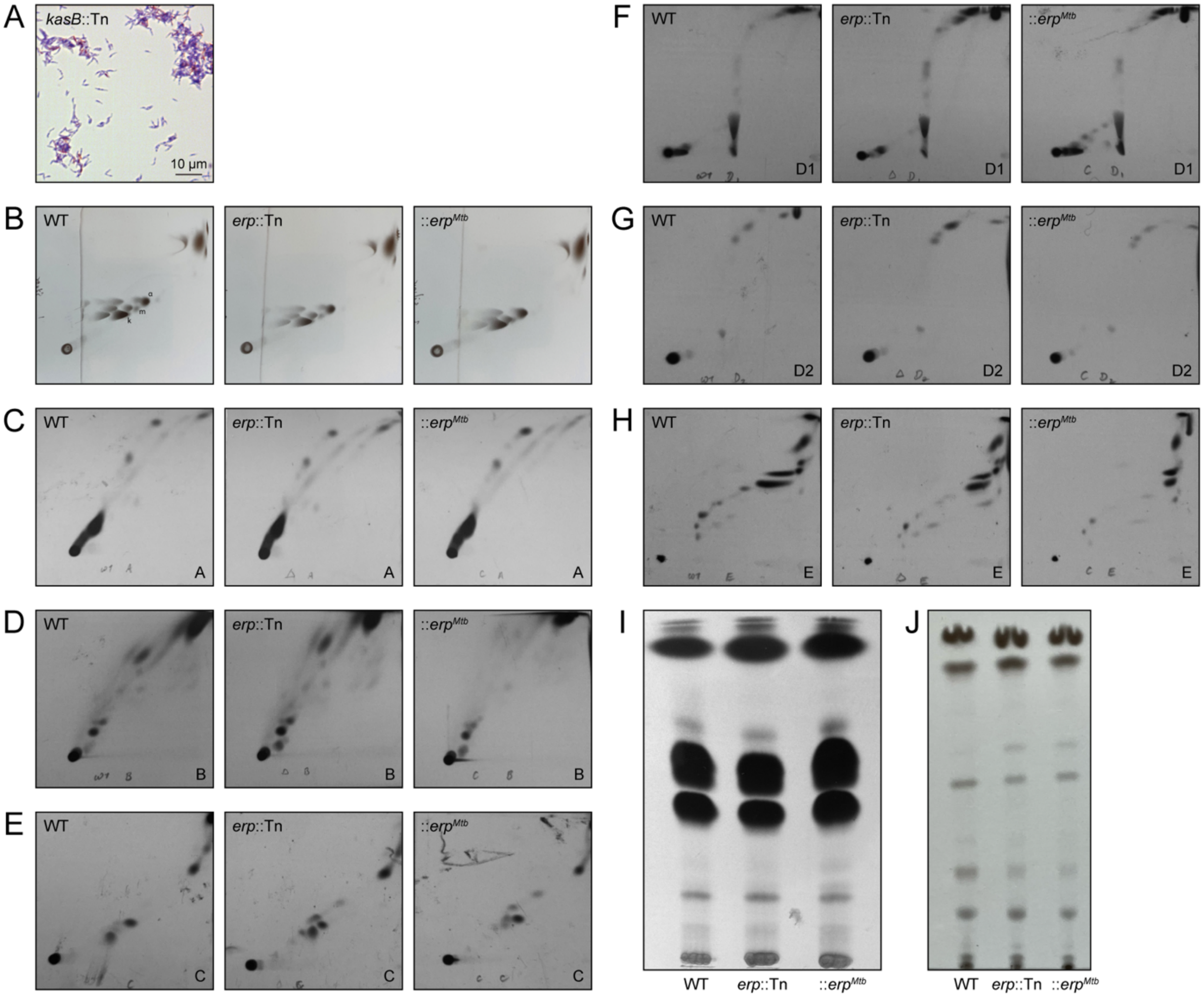



**Fig. S3.** Erp does not affect lipid composition of mycobacteria. *(A)* Acid-fast staining of *kasB*::Tn Mm stained with with Kinyoun stain. *(B–J)* Radioactive labelling analysis of mycobacterial lipids by thin layer chromatography (TLC) of WT *erp*::Tn and ::*erp*$^{Mtb}$ Mm. *(B)* Fatty acid methyl esters (FAMES) and Mycolic acid methyl esters (MAMES) TLC. *(C)* System A TLC. *(D)* System B TLC. *(E)* System C TLC. *(F)* System D1 TLC. *(G)* System D2 TLC. *(H)* System E TLC. *(I)* FAMES and MAMES TLC. *(J)* Trehalose monomycolated (TMM) and Trehalose dimycolate (TDM) TLC.

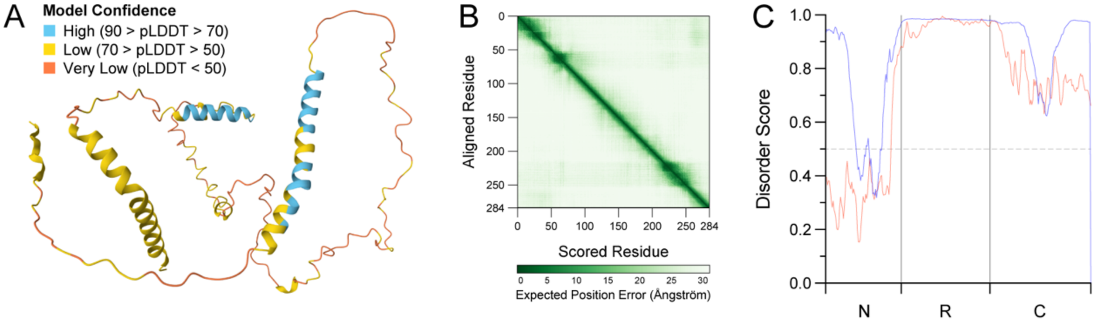



**Fig. S4.** Structural confidence, inter-domain confidence, and disorder prediction of Mtb Erp. *(A)* AlphaFold model (AF-P9WIQ7-F1 v6) colored by per-residue local confidence (pLDDT). *(B)* Predicted aligned error (PAE, Å) for each residue pair; low values indicate confident relative positioning, high values indicate uncertain placement. *(C)* AIUPred disorder score by residue (red, v1; blue, v2); scores >0.5 indicate predicted disorder.

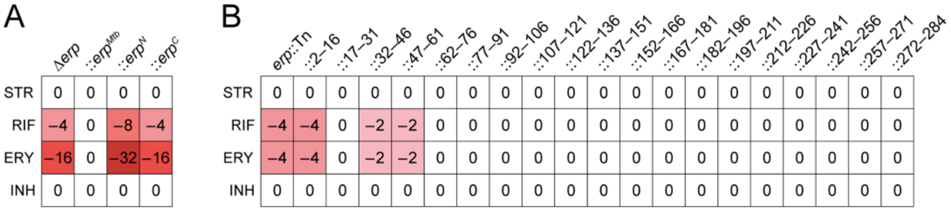

A

| | $\Delta erp$ | $::erp^{Mtb}$ | $::erp^{N}$ | $::erp^{C}$ |
|---|---|---|---|---|
| STR | 0 | 0 | 0 | 0 |
| RIF | –4 | 0 | –8 | –4 |
| ERY | –16 | 0 | –32 | –16 |
| INH | 0 | 0 | 0 | 0 |

B

| | *erp*::Tn | ::2–16 | ::17–31 | ::32–46 | ::47–61 | ::62–76 | ::77–91 | ::92–106 | ::107–121 | ::122–136 | ::137–151 | ::152–166 | ::167–181 | ::182–196 | ::197–211 | ::212–226 | ::227–241 | ::242–256 | ::257–271 | ::272–284 |
|---|---|---|---|---|---|---|---|---|---|---|---|---|---|---|---|---|---|---|---|---|
| STR | 0 | 0 | 0 | 0 | 0 | 0 | 0 | 0 | 0 | 0 | 0 | 0 | 0 | 0 | 0 | 0 | 0 | 0 | 0 | 0 |
| RIF | –4 | –4 | 0 | –2 | –2 | 0 | 0 | 0 | 0 | 0 | 0 | 0 | 0 | 0 | 0 | 0 | 0 | 0 | 0 | 0 |
| ERY | –4 | –4 | 0 | –2 | –2 | 0 | 0 | 0 | 0 | 0 | 0 | 0 | 0 | 0 | 0 | 0 | 0 | 0 | 0 | 0 |
| INH | 0 | 0 | 0 | 0 | 0 | 0 | 0 | 0 | 0 | 0 | 0 | 0 | 0 | 0 | 0 | 0 | 0 | 0 | 0 | 0 |

**Fig. S5.** Individual terminal domains of Erp are insufficient for antibiotic resistance, but most alanine substitutions are tolerated. Fold change in drug MICs relative to WT, determined after 10-day incubation at 33°C on 7H10 agar. STR, streptomycin; RIF, rifampicin; ERY, erythromycin; INH, isoniazid. *(A)* $\Delta erp$, $::erp^{N}$ and $::erp^{C}$ Mm. *(B)* *erp*::Tn and alanine-substitution mutant Mm strains; labels give residue range substituted.

### Tables

**Table S1.** Bacterial strains used in this study.

| Background | Construct | Label | Source | Figure |
|---|---|---|---|---|
| M | – | – | Ramakrishnan 1994 (21) | 1D, 3A–D, S1A, S1C–D, S2A, S3B–J, S5A |
| M | – | EBFP2 | Takaki 2013 (2) | 1B, 1C |
| M | – | mWasabi | Takaki 2013 (2) | 1A |
| M | – | tdTomato | Takaki 2013 (2) | 1E–I, 5A–D, S1B, S1E–F, S2B, S5B |
| Δ*erp* | – | – | Cosma 2006 (22) | 3A–B, 3C, S1A, S1C, S5A |
| Δ*erp* | – | tdTomato | Takaki 2013 (2) | 1A–C, 1F–I, S1B, S1F |
| Δ*erp* | $erp^{Mtb}$ | – | | S5A |
| Δ*erp* | $erp^{N}$ | – | | S5A |
| Δ*erp* | $erp^{C}$ | – | | S5A |
| *erp*::Tn | – | – | | 1D, 3C, 4N–P, 6B, 6E, S1A, S1C–D, S2A, S3B–J |
| *erp*::Tn | – | tdTomato | | 1E, 4Q–S, 5A–D, 6C, 6F, S1B, S1E–F, S2B, S5B |
| *erp*::Tn | $erp^{Mtb}$ | – | | 1D, 4N–P, 6B, 6E, S1D, S2C, S3B–J |
| *erp*::Tn | $erp^{Mtb}$ | tdTomato | | 1E, 4Q–S, 6C, 6F, S1E–F |
| *erp*::Tn | $erp^{Mm}$ | – | | S1D |
| *erp*::Tn | $erp^{Mm}$ | tdTomato | | S1E–F |
| *erp*::Tn | $erp^{Ms}$ | – | | 6B |
| *erp*::Tn | $erp^{Ms}$ | tdTomato | | 6C |
| *erp*::Tn | $erp^{Ml}$ | – | | 6B |
| *erp*::Tn | $erp^{Ml}$ | tdTomato | | 6C |
| *erp*::Tn | $erp^{Mtb}$*-3×FLAG* | – | | 2D, S2A, S2C |
| *erp*::Tn | $erp^{Mtb}$*-3×FLAG* | tdTomato | | S2B |
| *erp*::Tn | $erp^{\Delta S}$ | – | | 1D |
| *erp*::Tn | $erp^{\Delta S}$ | tdTomato | | 1E |
| *erp*::Tn | $erp^{\Delta N}$ | – | | 4O |
| *erp*::Tn | $erp^{\Delta N}$ | tdTomato | | 4R |
| *erp*::Tn | $erp^{\Delta R}$ | – | | 4N |

| | | | | |
|---|---|---|---|---|
| *erp*::Tn | $erp^{\Delta R}$ | tdTomato | | 4Q |
| *erp*::Tn | $erp^{\Delta C}$ | – | | 4P |
| *erp*::Tn | $erp^{\Delta C}$ | tdTomato | | 4S |
| *erp*::Tn | $erp^{\Delta R\text{-}Ms\text{-}R}$ | – | | 6E |
| *erp*::Tn | $erp^{\Delta R\text{-}Ms\text{-}R}$ | tdTomato | | 6F |
| *erp*::Tn | $erp^{\Delta R\text{-}Ml\text{-}R}$ | – | | 6E |
| *erp*::Tn | $erp^{\Delta R\text{-}Ml\text{-}R}$ | tdTomato | | 6F |
| *erp*::Tn | $erp^{Mtb}$*-Scarlet* | – | | 2E–G |
| *erp*::Tn | $erp^{\Delta S}$*-Scarlet* | – | | 2H–J |
| *erp*::Tn | $erp^{\Delta N}$*-Scarlet* | – | | 4H–J |
| *erp*::Tn | $erp^{\Delta R}$*-Scarlet* | – | | 4E–G |
| *erp*::Tn | $erp^{\Delta C}$*-Scarlet* | – | | 4K–M |
| *erp*::Tn | $erp^{Mtb}$*(2-16>A)* | tdTomato | | 5A, S5B |
| *erp*::Tn | $erp^{Mtb}$*(17-31>A)* | tdTomato | | S5B |
| *erp*::Tn | $erp^{Mtb}$*(32-46>A)* | tdTomato | | S5B |
| *erp*::Tn | $erp^{Mtb}$*(47-61>A)* | tdTomato | | S5B |
| *erp*::Tn | $erp^{Mtb}$*(62-76>A)* | tdTomato | | 5B, S5B |
| *erp*::Tn | $erp^{Mtb}$*(77-91>A)* | tdTomato | | S5B |
| *erp*::Tn | $erp^{Mtb}$*(92-106>A)* | tdTomato | | 5C, S5B |
| *erp*::Tn | $erp^{Mtb}$*(107-121>A)* | tdTomato | | S5B |
| *erp*::Tn | $erp^{Mtb}$*(122-136>A)* | tdTomato | | S5B |
| *erp*::Tn | $erp^{Mtb}$*(137-151>A)* | tdTomato | | S5B |
| *erp*::Tn | $erp^{Mtb}$*(152-166>A)* | tdTomato | | S5B |
| *erp*::Tn | $erp^{Mtb}$*(167-181>A)* | tdTomato | | S5B |
| *erp*::Tn | $erp^{Mtb}$*(182-196>A)* | tdTomato | | S5B |
| *erp*::Tn | $erp^{Mtb}$*(197-211>A)* | tdTomato | | S5B |
| *erp*::Tn | $erp^{Mtb}$*(212-226>A)* | tdTomato | | S5B |
| *erp*::Tn | $erp^{Mtb}$*(227-241>A)* | tdTomato | | S5B |
| *erp*::Tn | $erp^{Mtb}$*(242-256>A)* | tdTomato | | 5D, S5B |
| *erp*::Tn | $erp^{Mtb}$*(257-271>A)* | tdTomato | | S5B |
| *erp*::Tn | $erp^{Mtb}$*(272-284>A)* | tdTomato | | S5B |
| *blaC*::Tn | – | – | | 2C |
| *blaC*::Tn | *BlaTEM-1** | – | | 2C |
| *blaC*::Tn | *sig-BlaTEM-1** | – | | 2C |
| *blaC*::Tn | *erp-BlaTEM-1** | – | | 2C |
| *blaC*::Tn | $erp^{\Delta S}$*-BlaTEM-1** | – | | 2C |
| *kasB*::Tn | – | – | Gao 2003 (4) | S3A |
| *Rv2212*::Tn | – | tdTomato | | 1F |

**Table S2.** Constructs used in this study.

| Plasmid | Description | Source and Identifier |
|---|---|---|
| pTEC15 | *pmsp12*::*wasabi* | Takaki 2013 (2), RRID: Addgene_30174 |
| pTEC18 | *pmsp12*::*EBFP2* | Takaki 2013 (2), RRID: Addgene_30177 |
| pTEC27 | *pmsp12*::*tdTomato* | Takaki 2013 (2), RRID: Addgene_30182 |
| **Plasmid** | **Description** | **Cloning** |
| pJKS26 | ::$erp^{Mtb}$ | Upstream intergenic region and $erp^{Mtb}$ ORF amplified with JS13 and JS14 and Gibson Assembled into pYUB178 cut with HpaI (NEB) |
| pJKS27 | ::$erp^{Mtb-N}$ | Upstream intergenic region and $erp^{Mtb-N}$ ORF amplified with JS13 and JS15 and Gibson Assembled into pYUB178 cut with HpaI (NEB) |
| pJKS28 | ::$erp^{Mtb\Delta C}$ | Upstream intergenic region and $erp^{Mtb\Delta C}$ ORF amplified with JS13 and JS16 and Gibson Assembled into pYUB178 cut with HpaI (NEB) |
| pJKS84 | Tn HygR resolvase | |
| pJKS106 | ::$erp^{Mtb-C}$ | Site-directed mutagenesis of pJKS26 with JS214 and JS215 |
| pJKS112 | ::$erp^{Mtb\Delta R}$ | Site-directed mutagenesis of pJKS26 with JS212 and JS213 |
| pJKS117 | ::$erp^{Mm}$ | $erp^{Mm}$ ORF amplified with JS231 and JS19 and Gibson Assembled pJKS26 linearized with JS105 and JS229 |
| pJKS118 | ::$erp^{Ms}$ | $erp^{Ms}$ ORF amplified with JS232 and JS24 and Gibson Assembled pJKS26 linearized with JS105 and JS229 |
| pJKS119 | ::$erp^{Ml}$ | $erp^{Ml}$ ORF amplified with JS233 and JS64 and Gibson Assembled pJKS26 linearized with JS105 and JS229 |
| pJKS122 | ::$erp^{Mtb\Delta S}$ | Site-directed mutagenesis of pJKS26 with JS227 and JS228 |
| pJKS154 | ::$erp^{Mtb}$*-3×FLAG* | Site-directed mutagenesis of pJKS26 with JS269 and JS270 |
| pJKS162 | ::$erp^{Mtb}$ *[2–16 > A]* | Site-directed mutagenesis of pJKS26 with JS306 and JS307 |
| pJKS163 | ::$erp^{Mtb}$ *[17–31 > A]* | Site-directed mutagenesis of pJKS26 with JS308 and JS309 |
| pJKS164 | ::$erp^{Mtb}$ *[32–46 > A]* | Site-directed mutagenesis of pJKS26 with JS310 and JS311 |
| pJKS165 | ::$erp^{Mtb}$ *[47–61 > A]* | Site-directed mutagenesis of pJKS26 with JS312 and JS313 |
| pJKS166 | ::$erp^{Mtb}$ *[62–76 > A]* | Site-directed mutagenesis of pJKS26 with JS314 and JS315 |
| pJKS167 | ::$erp^{Mtb}$ *[77–91 > A]* | Site-directed mutagenesis of pJKS26 with JS316 and JS317 |
| pJKS168 | ::$erp^{Mtb}$ *[92–106 > A]* | Site-directed mutagenesis of pJKS26 with JS318 and JS319 |
| pJKS169 | ::$erp^{Mtb}$ *[107–121 > A]* | Site-directed mutagenesis of pJKS26 with JS320 and JS321 |
| pJKS170 | ::$erp^{Mtb}$ *[122–136 > A]* | Site-directed mutagenesis of pJKS26 with JS366 and JS367 |
| pJKS171 | ::$erp^{Mtb}$ *[137–151 > A]* | Site-directed mutagenesis of pJKS26 with JS324 and JS325 |
| pJKS172 | ::$erp^{Mtb}$ *[152–166 > A]* | Site-directed mutagenesis of pJKS26 with JS326 and JS327 |
| pJKS173 | ::$erp^{Mtb}$ *[167–181 > A]* | Site-directed mutagenesis of pJKS26 with JS328 and JS329 |
| pJKS174 | ::$erp^{Mtb}$ *[182–196 > A]* | Site-directed mutagenesis of pJKS26 with JS330 and JS331 |
| pJKS175 | ::$erp^{Mtb}$ *[197–211 > A]* | Site-directed mutagenesis of pJKS26 with JS332 and JS333 |
| pJKS176 | ::$erp^{Mtb}$ *[212–226 > A]* | Site-directed mutagenesis of pJKS26 with JS334 and JS335 |
| pJKS177 | ::$erp^{Mtb}$ *[227–241 > A]* | Site-directed mutagenesis of pJKS26 with JS336 and JS337 |
| pJKS178 | ::$erp^{Mtb}$ *[242–256 > A]* | Site-directed mutagenesis of pJKS26 with JS338 and JS339 |
| pJKS179 | ::$erp^{Mtb}$ *[257–271 > A]* | Site-directed mutagenesis of pJKS26 with JS368 and JS369 |
| pJKS180 | ::$erp^{Mtb}$ *[272–284 > A]* | Site-directed mutagenesis of pJKS26 with JS370 and JS371 |
| pJKS182 | ::$erp^{Mtb}$*-mScarlet2-I* | IVA of mScarlet2–I amplified with JS356 and JS357 into pJKS16 (Hyg version of pJKS26) linearized with JS105 and JS270 |

| | | |
|---|---|---|
| pJKS184 | ::$erp^{Mtb\Delta R\text{-}Ms\text{-}R}$ | IVA of $erp^{Ms\text{-}R}$ amplified with JS346 and JS347 into pJKS26 linearized with JS344 and JS345 |
| pJKS185 | ::$erp^{Mtb\Delta R\text{-}Ml\text{-}R}$ | IVA of $erp^{Ml\text{-}R}$ amplified with JS348 and JS349 into pJKS26 linearized with JS344 and JS345 |
| pJKS207 | ::$erp^{Mtb}$*-BlaTEM-1** | IVA of *BlaTEM-1** from pUC19 with JS431 and JS434 into pJKS26 with JS105 and JS270 |
| pJKS209 | ::$erp^{Mtb\Delta S}$*-BlaTEM-1** | IVA of *BlaTEM-1** from pUC19 with JS431 and JS434 into pJKS122 with JS105 and JS270 |
| pJKS210 | ::$erp^{Mtb}$*sig-BlaTEM-1** | IVA of *BlaTEM-1** from pUC19 with JS432 and JS434 into pJKS26 with JS105 and JS529 |
| pJKS219 | ::$erp^{Mtb\Delta N}$ | Site directed mutagenesis of pJKS26 with JS452 and JS453 |
| pJKS221 | ::*BlaTEM-1** | IVA of *BlaTEM-1** from pUC19 with JS454 and JS434 into pJKS26 with JS105 and JS229 |
| pJKS231 | ::$erp^{Mtb\Delta S}$*-mScarlet2-I* | Restriction cloning of ApaLI (NEB) and PpuMI (NEB) fragment from pJKS182 into pJKS122 |
| pJKS232 | ::$erp^{Mtb\Delta N}$*-mScarlet2-I* | Restriction cloning of ApaLI (NEB) and PpuMI (NEB) fragment from pJKS182 into pJKS219 |
| pJKS233 | ::$erp^{Mtb\Delta R}$*-mScarlet2-I* | IVA of mScarlet2–I amplified with JS356 and JS357 into pJKS98 (Hyg version of pJKS112) linearized with JS105 and JS270 |
| pJKS234 | ::$erp^{Mtb\Delta C}$*-mScarlet2-I* | IVA of mScarlet2–I amplified with JS500 and JS357 into pJKS18 (Hyg version of pJKS28) linearized with JS105 and JS300 |

**Table S3.** Oligonucleotides used in this study.

**Genotyping by HMRA**

| Description | Source | Sequence (5’–3’) |
| --- | --- | --- |
| $irf8^{st95}$ forward primer | Pagán 2015 (23) | TGGATGCCGTGAGTATGTAC |
| $irf8^{st95}$ reverse primer | Pagán 2015 (23) | CCTCCCACTGCAGTCCATTA |

**Cloning**

| ID | Sequence (5’–3’) |
| --- | --- |
| JS13 | CGATGTCGACGTAGTTGGTAACCGACCTTGCTGGCAAAAC |
| JS14 | CGATCGTACGCTAGTTTTAGGCGACCGGCACGGT |
| JS15 | CGATCGTACGCTAGTTTTAGGTCAGGCTGGGCACCGG |
| JS16 | CGATCGTACGCTAGTTTTAGTTGGCGCCGCCCAGCGC |
| JS19 | CGATCGTACGCTAGTTTTAGATCGGCGGTACCGCGGCT |
| JS24 | GATCGTACGCTAGTTTCAGGCAGGCGGCGGCAC |
| JS62 | CGATCGTACGCTAGTTCTACGTGACAGGAATCAGTG |
| JS105 | TAAAACTAGCGTACGATCGACTGCCAGGCA |
| JS212 | GTGCCCAGCCTGACCGAAATCCCGATTACGACGCCGGTC |
| JS213 | CGTAATCGGGATTTCGGTCAGGCTGGGCACCGGCG |
| JS214 | GCCCTGGCAGTTGCAGAAATCCCGATTACGACGCCGGTC |
| JS215 | CGTAATCGGGATTTCTGCAACTGCCAGGGCGGCGA |
| JS227 | GAGACTTCCGTGAGTCCTTGTGCATATTTTCTTG |
| JS228 | ACAAGGACTCACGGAAGTCTCCTCAATCTGGAT |
| JS229 | GGAAGTCTCCTCAATCTGGATTATGTGTGG |
| JS231 | ATTGAGGAGACTTCCGTGCCGAATCGACGCCGACG |
| JS232 | ATTGAGGAGACTTCCGTGCCGAACCGCCGTCGA |
| JS233 | ATTGAGGAGACTTCCGTGCCGAACCGACGCCGA |
| JS269 | GGCAGCGACTACAAAGACCATGACGGTGATTATAAAGATCATGACATCGACTACAAGGAT<br>GACGATGACAAGTAAAACTAGCGTACGATC |
| JS270 | GGCGACCGGCACGGTGATTGGGTC |
| JS300 | GTTGGCGCCGCCCAGCGC |
| JS306 | CACGGAAGTCTCCTCAATCTGGATTATGTG |
| JS307 | GCCGCAGCCGCGGCTGCGGCCGCAGCCGCGGCTGCCGCGGCCGCGGCCGCCCTGGC<br>AGTTGCA |
| JS308 | GACCGCGCTCATGGCTGTCG |
| JS309 | GCCGCAGCCGCGGCTGCGGCCGCAGCCGCGGCTGCCGCGGCCGCGGAATCAACCGAA<br>ACGACCGAGCG |
| JS310 | GTAGACAAGAAAATATGCACAAGGACTTGC |
| JS311 | GCCGCAGCCGCGGCTGCGGCCGCAGCCGCGGCTGCCGCGGCCGCGCAGGCGGCGGT<br>GTTGACC |
| JS312 | CTTGAATTCATGGTGCTCGGG |
| JS313 | GCCGCAGCCGCGGCTGCGGCCGCAGCCGCGGCTGCCGCGGCCGCGCTATCGCAGGG<br>GTTGTCCCAG |
| JS314 | CGCGGACATCAGCTCGCC |

| | |
|---|---|
| JS315 | GCCGCAGCCGCGGCTGCGGCCGCAGCCGCGGCTGCCGCGGCCGCGCCCAGCCTGACCGGGAGC |
| JS316 | CACCGGCGGTATGTTGATCC |
| JS317 | GCCGCAGCCGCGGCTGCGGCCGCAGCCGCGGCTGCCGCGGCCGCGCCTGGCCTGACTAGTCCGGG |
| JS318 | ACCGGTTAGACCCGTGCTGGC |
| JS319 | GCCGCAGCCGCGGCTGCGGCCGCAGCCGCGGCTGCCGCGGCCGCGCCGGGCCTCACCGACCCT |
| JS320 | GCTGGTCAATCCCGGGCTGGTCAATCCCGGACT |
| JS321 | GCCGCAGCCGCGGCTGCGGCCGCAGCCGCGGCTGCCGCGGCCGCGACCCTGCCCGGATCACTCG |
| JS324 | TGGCGCCAGGGTGGTGCCGGG |
| JS325 | GCCGCAGCCGCGGCTGCGGCCGCAGCCGCGGCTGCCGCGGCCGCGACCAGCCCGACCGGGGCGACG |
| JS326 | CAGCGCGGGGTTGGTGAGC |
| JS327 | GCCGCAGCCGCGGCTGCGGCCGCAGCCGCGGCTGCCGCGGCCGCGTTGGATCCCGCGCTGGGC |
| JS328 | ACCCGTCGGGCTGGTCAATCCCGGCGT |
| JS329 | GCCGCAGCCGCGGCTGCGGCCGCAGCCGCGGCTGCCGCGGCCGCGCCGGTCGGATTGGATCCCG |
| JS330 | CGTCGTAATCGGGATTTCGTTGG |
| JS331 | GCCGCAGCCGCGGCTGCGGCCGCAGCCGCGGCTGCCGCGGCCGCGGGTGATCCAACACTGGGGACCATA |
| JS332 | GAGGATCGGATAGGTGCCGTCAGC |
| JS333 | GCCGCAGCCGCGGCTGCGGCCGCAGCCGCGGCTGCCGCGGCCGCGTCCACCGGCGGCGGCGGTCT |
| JS334 | GGTGGTGGCGGGGCTGCT |
| JS335 | GCCGCAGCCGCGGCTGCGGCCGCAGCCGCGGCTGCCGCGGCCGCGAACGAGTTGGGCGCCAGTCAG |
| JS336 | GGCCACCTGCATCACGTCGTT |
| JS337 | GCCGCAGCCGCGGCTGCGGCCGCAGCCGCGGCTGCCGCGGCCGCGCTAATGCCGTCGATCATGCAGG |
| JS338 | CACACCTTTTAGCAGGTCGATAGCCTGACT |
| JS339 | GCCGCAGCCGCGGCTGCGGCCGCAGCCGCGGCTGCCGCGGCCGCGGCGCCGGCAGCCAGCCCG |
| JS344 | GAAATCCCGATTACGACGCCGGTC |
| JS345 | GGTCAGGCTGGGCACCGGCG |
| JS346 | CGCCGGTGCCCAGCCTGACCGGTGGCGCCGCGACGCCGTCGCTGG |
| JS347 | GGCGTCGTAATCGGGATTTCACCGGGTGCGGGCAGGCC |
| JS348 | CGCCGGTGCCCAGCCTGACCGGCACCGATGATCCAGGTAAT |
| JS349 | GGCGTCGTAATCGGGATTTCGCTGGGGCAGGTGCCACC |
| JS356 | CAATCACCGTGCCGGTCGCCGGCGGCGGCGGCAGCATGGATAGCACTGAG |
| JS357 | TCGATCGTACGCTAGTTTTAAGAACCGCCACTGCCTCC |
| JS366 | CCCGGACTGGTAAGGGCAGG |
| JS367 | CCTGACGCCAGCCGCAGCCGCGGCTGCGGCCGCAGCCGCGGCTGCCGCGGCCGCGACGCCCGGCGTGGGGGCCAATCCGGCGCTCACCAA |
| JS368 | GGACGGCCTGCATGATCGACG |
| JS369 | AGAATGGCGGCGCGGCCGCCGCAGCCGCGGCTGCGGCCGCAGCCGCGGCTGCCGCGGCCGCGGCGGTGCCACCGACGGACCCA |

| | |
|---|---|
| JS370 | CGGGACCGGCGGGCTGGCTG |
| JS371 | CCCATCCCCGCGGCCGCGGCCGCGGCTGCGGCCGCAGCCGCGGCTGCCGCGGCCGC<br>GTAAAACTAGCGTACGATCGACTGCCAGGCA |
| JS431 | CCAATCACCGTGCCGGTCGCCGGTGGATCTCACCCAGAAACGCTGGTGAAAG |
| JS432 | CTGGCAGTTGCAGGTGGATCTCACCCAGAAACGCTGGTGAAAG |
| JS434 | TGATGCCTGGCAGTCGATCGTACGCTAGTTTTACCAATGCTTAATCAGTGAGGCACC |
| JS452 | GGGAGCGGCGATGCCAGCAC |
| JS453 | TGCAACTGCCAGGGCGGCGA |
| JS454 | CCACACATAATCCAGATTGAGGAGACTTCCGTGGGTGGATCTCACCCAGAAACGCT |
| JS500 | CCGCGCTGGGCGGCGCCAACGGCGGCGGCGGCAGCATGGATAGCACTGAG |
| JS529 | GGTGAGATCCACCTGCAACTGCCAGGGCGGCGA |

**Table S4.** Reagents and resources used in this study.

| Reagent/Resource | Source | Identifier |
| --- | --- | --- |
| **Antibodies** | | |
| Anti-FLAG M2 | Sigma-Aldrich | Cat# F3165 |
| Anti-Mouse IgG DyLight™ 800 4× PEG Conjugate | Cell Signaling Technologies | Cat# 5257 |
| **Chemicals, Proteins and Reagents** | | |
| [1,2-$^{14}C$] acetic acid | Perkin Elmer | |
| Agarose | Bio Gene Ltd | Cat# 300-200 |
| Albumin Standard | Thermo Scientific | Cat# 23209 |
| Ampicillin | VWR | Cat# A051-B |
| BD Difco Middlebrook 7H9 broth base | Fisher Scientific | Cat# DF0713-17-9 |
| BSA (bovine serum albumin), Fraction V | Sigma-Aldrich | Cat# A7906 |
| Carbenicillin | Sigma-Aldrich | Cat# C1389 |
| cOmplete™, EDTA-free Protease Inhibitor Cocktail tablet | Roche | Cat# 05056489001 |
| DMEM | Life Technologies | Cat# 31053028 |
| DMSO | Fisher | Cat# BP231 |
| Erythromycin | Sigma-Aldrich | Cat# E5389 |
| Ethanol, absolute | Fisher | Cat# E/0650DF/C17 |
| FCS (fetal calf serum) | Gibco | Cat# 10270106 |
| Genapol X-080 | Sigma-Aldrich | Cat# 48750 |
| Glucose | Formedium Ltd | Cat# GLU04 |
| Hygromycin B | Cambridge Bioscience | Cat# H011 |
| Instant Ocean Salt | ZM Systems | |
| Isoniazid | Sigma-Aldrich | Cat# I3377 |
| Kanamycin | Formedium Ltd | Cat# KAN0005 |
| L-glutamine | Thermo Scientific | Cat# 25030024 |
| Middlebrook 7H10 agar base | Sigma-Aldrich | Cat# M0303 |
| Oleic Acid | Sigma-Aldrich | Cat# O1008 |
| Penicillin G | Sigma-Aldrich | Cat# 13752 |
| Phenol Red Sodium Salt | Sigma-Aldrich | Cat# P5530 |
| PMA (Phorbol 12-myristate 13-acetate) | Sigma-Aldrich | Cat# P1585 |
| Precision Melt Supermix | BioRad | Cat# 172-5112 |
| PTU (1-phenyl-2-thiourea) | Sigma-Aldrich | Cat# P7629 |
| Remel OADC Enrichment | Fisher Scientific | Cat# 11903262 |
| Rifampicin | Sigma-Aldrich | Cat# R3501 |
| RPMI | Thermo Fisher | Cat# R0883 |
| Skim Milk Powder | Sigma | Cat# 70166 |
| Sodium Chloride | Sigma-Aldrich | Cat# S7653 |
| Streptomycin | Cambridge Bioscience | Cat# S7769 |

| | | |
| --- | --- | --- |
| TopVision Low Melt Agarose | Thermo Fisher | Cat# R0801 |
| Tricaine (ethyl 3-amonobenzoate, methanesulfonic acid salt) | Fisher Scientific | Cat#10743661 |
| Tween®-80 | Fisher | Cat# 10389150 |
| Tween®20 | Sigma | Cat# T2700 |
| **Commercial Assays** | | |
| Cold Kinyoun Stain Kit | Atom Scientific | Cat# RRSK8-500 |
| Gibson Assembly Cloning Kit | New England BioLabs | Cat# E5510 |
| Pierce™ BCA Protein Assay Kit | Thermo Scientific | Cat# 23227 |
| **Experimental models: Cell Lines and Organisms** | | |
| RAW264.7 | ATCC | Cat# TIB-71 |
| THP-1 | ATCC | Cat# TIB-202 |
| Zebrafish (*Danio rerio*): wild-type AB strain | University of Cambridge | ZDB-GENO-960809-7 |
| Zebrafish: $irf8^{st95}$ | Shiau 2015 (15) | ZDB-ALT-150504-7 |
| Zebrafish: $\text{Tg(mpeg1:YFP)}^{\text{w200}}$ | Roca 2013 (24) | ZDB-ALT-130130-3 |
| **Software and Scripts** | | |
| Adobe Illustrator 2025 | Adobe | |
| Adobe Photoshop 2026 | Adobe | |
| Fiji | Schindelin 2012 (25) | |
| Fluorescent Pixel Count Macro | Takaki 2013 (2) | |
| IMOD | Kremer 1996 (11) | |
| NIS Elements 5.20 | Nikon | |
| Prism 11 | GraphPad | |
| RELION4 | Kimanius 2021 (14) | |
| SerialEM | Mastronarde 2005 (10) | |
| SnapGene 8 | SnapGene | |
| tom_deconv | Tegunov 2021 (13) | |
| Tomo3D | Agulleiro 2015 (12) | |

**Table S5.** Approximate inoculum CFU counts for zebrafish infections.

| Figure | Strain (CFU) |
| --- | --- |
| 3A | WT (~430), $\Delta erp$ (~430) |
| 3E | WT (~200), *erp*::Tn (~410), ::$erp^{Mtb}$ (~370), ::$erp^{\Delta S}$ (~400) |
| 3F | WT (~210), $\Delta erp$ (~230), *Rv2212*::Tn (~210) |
| 3I | WT (~100), $\Delta erp$ (~110) |
| 4Q | ::$erp^{Mtb}$ (~160), *erp*::Tn (~120), ::$erp^{\Delta R}$ (~150) |
| 4R | |
| 4S | |
| 5A | WT (~70), *erp*::Tn (~100), ::2–16 (~60) |
| 5B | WT (~80), *erp*::Tn (~70), ::62–76 (~80) |
| 5C | WT (~80), *erp*::Tn (~70), ::92–106 (~80) |
| 5D | WT (~140), *erp*::Tn (~160), ::242–256 (~150) |
| 6C | ::$erp^{Mtb}$ (~140), *erp*::Tn (~80), ::$erp^{Ms}$ (~170), ::$erp^{Ml}$ (~210) |
| 6F | ::$erp^{Mtb}$ (~170), *erp*::Tn (~370), ::$erp^{\Delta R\text{-}Ms\text{-}R}$, (~220) ::$erp^{\Delta R\text{-}Ml\text{-}R}$ (~230) |
| S1B | WT (~180), $\Delta erp$ (~400), *erp*::Tn (~270) |
| S1E | WT (~100), *erp*::Tn (~40), ::$erp^{Mtb}$ (~50), ::$erp^{Mm}$ (~90) |
| S2B | WT (~60), *erp*::Tn (~60), ::$erp^{Mtb}$*-3×FLAG* (~350) |

### Movies

**Movie S1.** Erp-Scarlet localizes to the septum and the new poles in growing Mm.
Bacteria grown on a 7H9 agarose pad at 33°C and imaged by confocal microscopy. Frames every 15 min for 39 h, 16 frames/s. Time stamp, hh:mm; scale bar, 10 µm. Representative of 3 independent experiments.

**Movie S2.** Erp∆S-Scarlet has diffuse cytoplasmic localization in growing Mm.
Bacteria grown on a 7H9 agarose pad at 33°C and imaged by confocal microscopy. Frames every 15 min for 39 h, 16 frames/s. Time stamp, hh:mm; scale bar, 20 µm. Representative of 3 independent experiments.

**Movie S3.** Erp∆R-Scarlet localizes to the septum and the new poles in growing Mm.
Bacteria grown on a 7H9 agarose pad at 33°C and imaged by confocal microscopy. Frames every 15 min for 40 h, 16 frames/s. Time stamp, hh:mm; scale bar, 20 µm. Representative of 3 independent experiments.

**Movie S4.** Erp∆N-Scarlet has diffuse localization with weak septal and polar signal in growing Mm.
Bacteria grown on a 7H9 agarose pad at 33°C and imaged by confocal microscopy. Frames every 15 min for 40 h, 16 frames/s. Time stamp, hh:mm; scale bar, 20 µm. Representative of 3 independent experiments.

**Movie S5.** Erp∆C-Scarlet has diffuse localization with some septal and polar signal in growing Mm.
Bacteria grown on a 7H9 agarose pad at 33°C and imaged by confocal microscopy. Frames every 15 min for 31 h, 16 frames/s. Time stamp, hh:mm; scale bar, 20 µm. Representative of 3 independent experiments.

### SI References


1. J. Garcia-Nafria, J. F. Watson, I. H. Greger, IVA cloning: A single-tube universal cloning system exploiting bacterial In Vivo Assembly. *Sci Rep* **6**, 27459 (2016).
2. K. Takaki, J. M. Davis, K. Winglee, L. Ramakrishnan, Evaluation of the pathogenesis and treatment of Mycobacterium marinum infection in zebrafish. *Nat Protoc* **8**, 1114-1124 (2013).
3. A. A. Miles, S. S. Misra, J. O. Irwin, The estimation of the bactericidal power of the blood. *J Hyg (Lond)* **38**, 732-749 (1938).
4. L. Y. Gao *et al.*, Requirement for kasB in Mycobacterium mycolic acid biosynthesis, cell wall impermeability and intracellular survival: implications for therapy. *Mol Microbiol* **49**, 1547-1563 (2003).
5. P. Andersen, D. Askgaard, L. Ljungqvist, J. Bennedsen, I. Heron, Proteins released from Mycobacterium tuberculosis during growth. *Infect Immun* **59**, 1905-1910 (1991).
6. L. Chiaradia *et al.*, Dissecting the mycobacterial cell envelope and defining the composition of the native mycomembrane. *Sci Rep* **7**, 12807 (2017).
7. K. G. Mawuenyega *et al.*, Mycobacterium tuberculosis functional network analysis by global subcellular protein profiling. *Mol Biol Cell* **16**, 396-404 (2005).
8. M. Rezwan, M. A. Laneelle, P. Sander, M. Daffe, Breaking down the wall: fractionation of mycobacteria. *J Microbiol Methods* **68**, 32-39 (2007).
9. M. Sani *et al.*, Direct visualization by cryo-EM of the mycobacterial capsular layer: a labile structure containing ESX-1-secreted proteins. *PLoS Pathog* **6**, e1000794 (2010).
10. D. N. Mastronarde, Automated electron microscope tomography using robust prediction of specimen movements. *J Struct Biol* **152**, 36-51 (2005).
11. J. R. Kremer, D. N. Mastronarde, J. R. McIntosh, Computer visualization of three-dimensional image data using IMOD. *J Struct Biol* **116**, 71-76 (1996).
12. J. I. Agulleiro, J. J. Fernandez, Tomo3D 2.0--exploitation of advanced vector extensions (AVX) for 3D reconstruction. *J Struct Biol* **189**, 147-152 (2015).
13. D. Tegunov, L. Xue, C. Dienemann, P. Cramer, J. Mahamid, Multi-particle cryo-EM refinement with M visualizes ribosome-antibiotic complex at 3.5 A in cells. *Nat Methods* **18**, 186-193 (2021).
14. D. Kimanius, L. Dong, G. Sharov, T. Nakane, S. H. W. Scheres, New tools for automated cryo-EM single-particle analysis in RELION-4.0. *Biochem J* **478**, 4169-4185 (2021).
15. C. E. Shiau, Z. Kaufman, A. M. Meireles, W. S. Talbot, Differential requirement for irf8 in formation of embryonic and adult macrophages in zebrafish. *PLoS One* **10**, e0117513 (2015).
16. S. Garritano *et al.*, Determining the effectiveness of High Resolution Melting analysis for SNP genotyping and mutation scanning at the TP53 locus. *BMC Genet* **10**, 5 (2009).
17. C. J. Cambier, S. M. O'Leary, M. P. O'Sullivan, J. Keane, L. Ramakrishnan, Phenolic Glycolipid Facilitates Mycobacterial Escape from Microbicidal Tissue-Resident Macrophages. *Immunity* **47**, 552-565 e554 (2017).
18. W. H. Conrad *et al.*, Mycobacterial ESX-1 secretion system mediates host cell lysis through bacterium contact-dependent gross membrane disruptions. *Proc Natl Acad Sci U S A* **114**, 1371-1376 (2017).
19. J. A. Cox *et al.*, THPP target assignment reveals EchA6 as an essential fatty acid shuttle in mycobacteria. *Nat Microbiol* **1**, 15006 (2016).
20. P. Singh *et al.*, NSC19723, a Thiacetazone-Like Benzaldehyde Thiosemicarbazone Improves the Efficacy of TB Drugs In Vitro and In Vivo. *Microbiol Spectr* **10**, e0259222 (2022).
21. L. Ramakrishnan, S. Falkow, Mycobacterium marinum persists in cultured mammalian cells in a temperature-restricted fashion. *Infect Immun* **62**, 3222-3229 (1994).
22. C. L. Cosma, K. Klein, R. Kim, D. Beery, L. Ramakrishnan, Mycobacterium marinum Erp is a virulence determinant required for cell wall integrity and intracellular survival. *Infect Immun* **74**, 3125-3133 (2006).

23. A. J. Pagan *et al.*, Myeloid Growth Factors Promote Resistance to Mycobacterial Infection by Curtailing Granuloma Necrosis through Macrophage Replenishment. *Cell Host Microbe* **18**, 15-26 (2015).
24. F. J. Roca, L. Ramakrishnan, TNF dually mediates resistance and susceptibility to mycobacteria via mitochondrial reactive oxygen species. *Cell* **153**, 521-534 (2013).
25. J. Schindelin *et al.*, Fiji: an open-source platform for biological-image analysis. *Nat Methods* **9**, 676-682 (2012).
